# CABLE: ridge regression on subject-aligned EEG outperforms two neural-network EEG-to-fMRI models in unseen subjects

**DOI:** 10.64898/2026.12.21.775936

**Authors:** Guhan Venkat, Tejas Bharadwaj, Unnat Parsana, Ashay Sarda, Vihaan Shringi, Raigne Yongbin Kim

**Affiliations:** Presonance

**Keywords:** simultaneous EEG–fMRI, EEG-to-fMRI prediction, cross-subject generalization, covariance alignment, ridge regression, linear baseline

## Abstract

Models that predict the blood-oxygen-level-dependent (BOLD) signal of functional magnetic resonance imaging (fMRI) from simultaneous electroencephalography (EEG) transfer poorly to subjects outside their training set. We compared two neural-network models with a linear one. The networks were NeuroBOLT, which is built on an EEG foundation model, and a reimplementation of the first version of MEL. The linear model, CABLE (Causal Alignment of Band-Limited EEG), is an ensemble of ridge regressions on lagged spectral and covariance features. Within each frequency band, CABLE whitens a subject’s EEG by a running spatial covariance estimated only from that subject’s earlier samples. A new subject therefore supplies no fMRI, labels or separate calibration recording. In a prespecified evaluation on identical subject-disjoint splits of the public NeuroBOLT dataset (22 subjects, eyes-closed rest), CABLE reached *r* = 0.41, against 0.30 for NeuroBOLT and 0.35 for MEL. With each subject held out in turn it reached 0.44, against 0.33 and 0.37, and was ahead of NeuroBOLT in all 22 subjects. In a post hoc control with training subjects matched, its leads were 0.096 and 0.052. On a resting-state dataset from another site, scanner and cap (33 subjects), CABLE again led (0.38 vs. 0.28 and 0.33). Trained only on the NeuroBOLT dataset, it was at least as accurate there as NeuroBOLT trained on the external data. On a task dataset (17 subjects), CABLE stayed ahead of NeuroBOLT (0.20 vs. 0.15) but did not differ from either MEL readout. On the NeuroBOLT dataset, on which CABLE was designed, four ridge models without covariance alignment already exceeded both networks with each subject held out (0.41). Alignment added 0.027 to the ensemble and 0.043 to a matched single model. With about 20 training subjects, no nonlinear readout we tried on CABLE’s features improved on ridge by more than 0.01 in development. CABLE needs about a minute and a half of a subject’s EEG as warm-up; its lead over NeuroBOLT appeared from 2.4 min into a recording and its lead over MEL from 4.4 min. Cardiac, ocular and muscle channels alone reached 0.31, 0.126 below CABLE. What CABLE predicts mostly reflects a subject’s fluctuating arousal state, and in four further cohorts its accuracy ranged from 0.01 to 0.39. A ridge model of the same design, fitted separately from fMRI to EEG, predicted held-out subjects’ slow EEG band-power fluctuations (*r* = 0.34; 0.45 for alpha power), although nonlinear networks were more accurate there. New EEG-to-fMRI models should be compared with linear baselines such as this one on subject-disjoint data.

## 1 Introduction

Electroencephalography (EEG) and functional magnetic resonance imaging (fMRI) measure different consequences of the same neural activity. Scalp EEG records summed postsynaptic currents with millisecond resolution (Nunez and Srinivasan, 2006), is inexpensive and can be worn outside the laboratory, but it resolves deep structures poorly. Blood-oxygen-level-dependent (BOLD) fMRI (Ogawa et al., 1990) localizes activity throughout the brain, including the thalamus and basal ganglia, but it is slow, costly and confined to the scanner. Recording both at once has shown that the two signals are coupled even in the absence of a task (Abreu et al., 2018; Huster et al., 2012; Jorge et al., 2014; Ritter and Villringer, 2006). Alpha power covaries negatively with occipital and parietal BOLD and positively with thalamic BOLD (de Munck et al., 2007; Goldman et al., 2002; Moosmann et al., 2003). Each resting-state network has a characteristic spectral signature (Laufs et al., 2003; Mantini et al., 2007). EEG indices of vigilance track the amplitude of the global BOLD signal (Chang et al., 2016; Falahpour et al., 2018; Liu et al., 2018; Wong et al., 2013). These relationships are consistent with the close link between BOLD and local field potentials (Logothetis et al., 2001).

If BOLD could be predicted from EEG accurately in subjects who were never scanned, EEG could stand in for fMRI in settings where a scanner is impractical. Early work learned regression models, or “fingerprints”, from simultaneous recordings and used them to estimate activity in deep regions such as the amygdala for neurofeedback (Keynan et al., 2019; Meir-Hasson et al., 2014). Most recent models are neural networks. Some learn bidirectional mappings between the modalities (Liu et al., 2022) or interpretable deep decoders (Kovalev et al., 2022). NeuroBOLT (Li et al., 2024b) predicts regional BOLD by fine-tuning LaBraM, an EEG foundation model pretrained on thousands of hours of recordings (Jiang et al., 2024), together with multi-scale spectral features. UnEBOLT (Li et al., 2026a) and UniEFS (Li et al., 2026b) extend this line to joint translation of many regions and to state-aware synthesis. The first version of MEL (Liu et al., 2026a) feeds band-power tokens that preserve electrode coordinates to ridge and neural-network readouts. NVCode (Sun et al., 2026), a concurrent preprint, generates regional fMRI from learned EEG codes with a stochastic interpolant. It appeared after our confirmatory analyses and is not part of our comparison. It reports higher held-out accuracy than ours on the NeuroBOLT dataset under its own protocol, whose split is not specified in the preprint. In its pooled table of eight datasets, a retrained NeuroBOLT scores 0.302 on held-out subjects. In the published NeuroBOLT evaluation, accuracy was *r* = 0.53 when the test data came from later in the training scans and 0.47 when they came from unseen subjects. Only the second setting matters if EEG is to stand in for fMRI in subjects who were never scanned.

Generalizing to new subjects is hard because the same neural activity reaches the scalp differently in different heads. Skull thickness and conductivity, cortical folding, electrode positions, contact impedance and residual scanner artifacts all change how sources mix and scale at the electrodes (Nunez and Srinivasan, 2006; Vorwerk et al., 2014). To a model trained on other subjects, these differences appear as a shift in the input distribution. Brain–computer interface research faced the same problem and addressed it with covariance-based alignment. Each subject’s data are re-centered so that their mean spatial covariance becomes the identity, either on the Riemannian manifold of covariance matrices (Barachant et al., 2012; Congedo et al., 2017; Rodrigues et al., 2019; Zanini et al., 2018) or in Euclidean space (He and Wu, 2020). Related harmonization methods improve regression from magneto- and electroencephalography (M/EEG) covariances across sites and devices (Mellot et al., 2023; Sabbagh et al., 2020). These methods are usually applied offline, with reference statistics computed from a whole session. In continuous prediction, such statistics would carry information from the future into the input (Kapoor and Narayanan, 2023). Online variants, which update the reference as data arrive, exist for brain–computer interface classification (Benaroch et al., 2021; Kobler et al., 2022; Kumar et al., 2024; Li et al., 2024a; Wimpff et al., 2023; Xu et al., 2020). To our knowledge, per-subject covariance alignment of either kind has not been used to predict BOLD from EEG. The nearest uses are offline re-centering for learning correlated representations of simultaneous EEG and fMRI (Ju et al., 2024), and Euclidean alignment tested as a harmonization step in predicting functional near-infrared spectroscopy signals from EEG (Jany et al., 2026).

Here we asked whether a linear model whose inputs are aligned causally within each subject predicts BOLD in new subjects better than two recent neural-network models. We built CABLE (Causal Alignment of Band-Limited EEG) to test this. CABLE aligns each subject’s EEG to that subject’s own running reference, estimated only from samples recorded earlier in the session, and reads out BOLD with an ensemble of ridge regressions. We compared it with NeuroBOLT, run from its released code, and with the first version of MEL, reimplemented from its description. All models used identical subject-disjoint splits of the NeuroBOLT dataset and of two external datasets, under an evaluation plan written before any confirmatory score was computed. We then asked how much of the lead comes from alignment, how much EEG the model needs before it reaches full accuracy, and where the remaining error lies. Last, we asked whether a ridge model of the same design, fitted separately from fMRI to EEG, predicts slow EEG power.

CABLE was more accurate than both comparison models in the primary evaluation and on an external resting-state dataset. On a task dataset it was more accurate than NeuroBOLT and did not differ from MEL. On the NeuroBOLT dataset, on which CABLE was designed, four ridge models without covariance alignment already exceeded both networks on held-out subjects. Alignment added a further 0.027 to the ensemble and 0.043 to a matched single model. On CABLE’s features, nonlinear readouts and foundation-model embeddings added at most 0.01 in development. CABLE needs about a minute and a half of a new subject’s EEG as warm-up, and in the first 2.4 min of a recording it had no lead over either network. In post hoc controls (Section 3.7), CABLE fitted on the same training subjects as the networks still led them, by 0.096 and 0.052 with each subject held out. Cardiac, ocular and muscle channels alone, without scalp EEG, reached 0.31, which is 0.126 below CABLE and 0.015 below NeuroBOLT. Later evaluations, summarized at the end of the Results, indicate that what CABLE predicts is largely state-related, that is, tied to a subject’s fluctuating arousal more than to stimulus-driven regional activity. They also show that its accuracy varies widely between recordings.

## 2 Methods

### 2.1 Datasets

#### NeuroBOLT dataset

The main dataset is the simultaneous EEG–fMRI data released with NeuroBOLT (Li et al., 2024b): 29 eyes-closed resting-state scans from 22 adults (15 subjects contributed one scan and 7 contributed two). Each scan contains 575 volumes acquired with a repetition time (TR) of 2.1 s (about 20 min), about 9.7 h in total. The released EEG files are sampled at 250 Hz and contain, besides the scalp electrodes, ocular, muscle and cardiac channels and, in 16 scans, four carbon-wire-loop motion sensors (van der Meer et al., 2016). We used the 26 scalp channels that NeuroBOLT uses, selected by an explicit allow-list (see Supplementary information): Fp1, Fp2, Fpz, F3, F4, F7, F8, Fz, FT9, FT10, C3, C4, Cz, T7, T8, TP9, TP10, P3, P4, P7, P8, Pz, POz, O1, O2 and Oz. In all 29 files, the EEG recording starts at the first volume trigger. The targets are the seven signals that NeuroBOLT predicts. Six are regional BOLD signals from the DiFuMo-64 atlas (Dadi et al., 2020): cuneus, Heschl’s gyrus, anterior middle frontal gyrus (MFG), anterior precuneus, putamen and thalamus. The seventh is the global signal.

#### External dataset 1: OpenNeuro ds003768

This dataset contains simultaneous 32-channel EEG and fMRI from 33 adults recorded at a different site, on a different scanner and with a different electrode cap (Gu et al., 2022, 2023; Markiewicz et al., 2021). We used the two 10-min eyes-closed resting-state runs of each subject (286 volumes, TR 2.1 s). We preprocessed the raw data with open-source tools and froze the pipeline before computing any quantity that related EEG to fMRI. Gradient artifacts were removed from the 5-kHz EEG by average artifact subtraction over 31 neighboring volumes, after sub-sample alignment of the epochs. Residuals were cleaned with optimal basis sets (Allen et al., 2000; Niazy et al., 2005). The data were then notch-filtered at the slice frequency and its harmonics, low-pass filtered at 70 Hz and resampled to 250 Hz.

Ballistocardiogram artifacts were removed by optimal basis sets fitted to heartbeat epochs detected in the electrocardiogram (Niazy et al., 2005). The fMRI data were corrected for slice timing and head motion. The anatomical image was registered to the MNI152NLin2009cAsym template from TemplateFlow (Ciric et al., 2022) with ANTs (Avants et al., 2008), and the DiFuMo-64 maps were warped into each run’s functional space. After 3-mm smoothing, regional series were estimated with nilearn (Abraham et al., 2014), regressing out six motion parameters, their derivatives and polynomial trends up to fourth order (as NeuroBOLT detrends). The global signal was the mean of the cleaned data within the brain mask. Runs were excluded, by a rule set before any EEG–fMRI quantity was computed, if maximum framewise displacement (Power et al., 2012) exceeded 3 mm or its mean exceeded 0.5 mm. One run lacked EEG and one was excluded for motion (maximum displacement 19.5 mm), leaving 64 runs from all 33 subjects. The cap has 30 scalp electrodes. For models that require NeuroBOLT’s channel layout, we created a 26-channel version from the 22 shared electrodes and spherical-spline interpolation (Perrin et al., 1989) of Fpz, POz, FT9 and FT10. We call this input VU-26, after the Vanderbilt University montage of the NeuroBOLT data.

#### External dataset 2: OpenNeuro ds000116

This dataset contains simultaneous EEG–fMRI from 17 adults performing auditory and visual oddball tasks, three runs per task of 170 volumes each (TR 2.0 s, 5.7 min) (Walz et al., 2013). We added it after the other confirmation results were known, because it is the external dataset named in the MEL preprint. Its analysis was fixed in an amendment to the plan before any EEG–fMRI quantity was computed on it. We started from the authors’ gradient-corrected EEG (34 electrodes derived from 43 bipolar pairs and re-referenced). We removed ballistocardiogram artifacts by optimal basis sets using the electrocardiogram, low-pass filtered at 70 Hz and resampled to 250 Hz. The fMRI data were processed as for ds003768, with the authors’ slice order. One run was excluded for motion (mean displacement 0.66 mm), leaving 101 runs. The VU-26 version comprised 20 shared electrodes and interpolated Fpz, POz, FT9, FT10, TP9 and TP10.

### 2.2 Targets and accuracy

All models were scored against the same target series, constructed with NeuroBOLT’s own formula. Each target series was low-pass filtered at 0.15 Hz (fifth-order zero-phase Butterworth at the TR rate) and scaled by the 95th percentile of its absolute value. Filtering the targets non-causally is legitimate because targets are never inputs. We call one continuous acquisition a scan (a “run” in the OpenNeuro datasets). For each scan we computed Pearson’s *r* between prediction and target at the TR sample times, averaged it over the seven signals, and averaged scans within a split or a subject. Scoring began at volume 12, so that every method had at least 24 s of EEG before the first scored volume (volumes 12–574 on the NeuroBOLT data, 12–285 on ds003768 and 12–169 on ds000116). Pearson’s *r* is invariant to affine rescaling of either series, so per-scan scaling conventions do not affect scores.

### 2.3 CABLE

CABLE has three stages (Fig. 1a): band-limited features computed every 0.8 s, alignment of those features to each subject’s own past, and a lagged ridge readout. One rule governs the features, the alignment and the lags: each is computed from EEG recorded before the trigger of the volume it helps to predict. There are two exceptions, both described below: the first 8-s segment of a recording, and the scaling of the members’ predictions before they are averaged. Features are computed on a grid of 0.8-s time bins whose edges are aligned to the first trigger, and every analysis window ends at a bin edge. Each feature family was checked with a perturbation test: after the first 8-s segment, changing the EEG after time *t* left every feature in bins ending at or before *t* unchanged.

**Figure 1.**
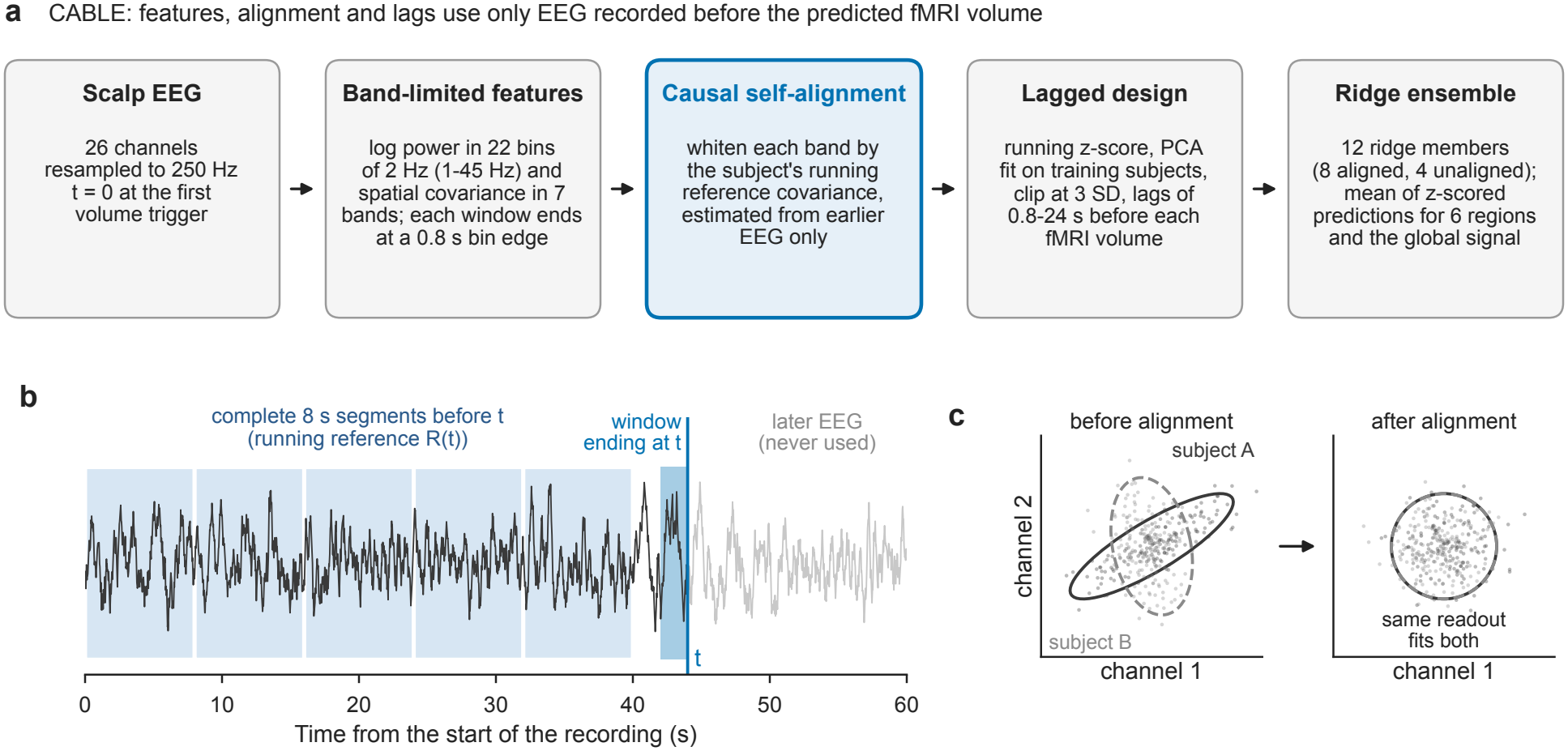
CABLE. **a**, Pipeline. Spectral and spatial covariance features are computed from windows that end at each 0.8-s bin edge. Each subject’s features are aligned to that subject’s own running reference. An ensemble of lagged ridge regressions then predicts six regional BOLD signals and the global signal. **b**, Causal reference (illustrative signal). The reference covariance at time *t* is the mean over all complete 8-s segments recorded before *t* (light blue); the analysis window ends at *t* (dark blue); later EEG (grey) is never used. A new subject therefore needs no fMRI, labels or separate calibration recording, only about a minute and a half of its own EEG as warm-up (Fig. 5c). **c**, Schematic of what alignment does, for two channels. Two subjects with different scaling and mixing (left) are each whitened by their own reference covariance (right), after which one linear readout can serve both.

#### Band-limited features

The EEG is band-passed between 1 and 45 Hz with a forward-only fourth-order Butterworth filter. For each time bin, the segment of length *L* ending at the bin edge (*L* = 2 or 4 s) is Hann-windowed. Log power is averaged within 22 frequency bins of 2 Hz from 1 to 45 Hz, giving 26 × 22 spectral features. For spatial covariance features, the average-referenced EEG is band-passed (forward-only) into seven bands (1–4, 4–8, 8–10, 10–13, 13–20, 20–30 and 30–45 Hz). For each band *b* and window ending at time bin *k*, the 26 × 26 sample covariance *C_b_* (*k)* is normalized to unit trace and mapped to log-Euclidean coordinates (Arsigny et al., 2006): the half-vectorization vech (log *C_b_*(*k*)), with off-diagonal elements scaled by √2. Time bins in which any channel exceeded 500 *μ*V during the preceding 0.8 s are marked invalid and filled with the most recent valid value.

#### Causal self-alignment

The alignment step re-centers each subject’s EEG on a reference built from that subject’s own past (Fig. 1b,c). We used three variants, all of which pass the perturbation test.

1. *Causal Euclidean alignment* (He and Wu, 2020). The average-referenced EEG *x*(*t*) is mapped to *x̃*(*t*) = *R*(*t*)^−1/2^*x*(*t*), where *R*(*t*) is the mean broadband (1–45 Hz) spatial covariance of all complete 8-s segments recorded before *t*, regularized as *R* + 10^−3^ tr(*R*)/*C* · *I* with *C* = 26. During the first 8-s segment, before any complete segment exists, the EEG is only divided by a scalar computed from that segment. This first segment is the one place where a feature can depend on EEG recorded up to 8 s later. Spectra and band covariances are then computed from the aligned signals *x~* (linear mixtures of the electrodes).
2. *Frequency-specific alignment.* For each 2-Hz frequency bin *f* (1-Hz bins for one member) and each window ending at time bin *k*, we form the real cross-spectral matrix *S _f_* (*k)* = Re(*Z _f_ Z^H^_f_)/n _f_* from the *n _f_* Fourier coefficients *Z _f_* that fall in the bin. The reference *R _f_* (*k*) is the mean of *S _f_* over all earlier windows, updated every 8 s and regularized by shrinkage toward a scaled identity (*λ* = 10^−3^ or 10^−2^). The feature is the log power of the re-centered signals,

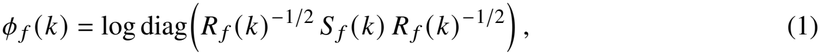

so each frequency bin is whitened by its own reference.
3. *Per-band Riemannian re-centering* (Zanini et al., 2018). For each band,

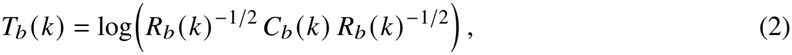

where *R_b_* (*k)* is the arithmetic mean of that band’s trace-normalized covariances from earlier windows (updated every 8 s; we used the arithmetic mean as an inexpensive stand-in for the Riemannian mean). The upper triangle of *T_b_* forms the features.

Because the reference accumulates from the start of the recording, it captures what is stable about a subject and a montage (gain, spatial mixing, spectral profile), and the aligned features keep only the fluctuations around it. Because the targets are standardized within each scan, stable between-subject differences carry no information about the scored quantity, and removing them costs nothing.

#### Lagged ridge readout

Each ensemble member takes one or two feature families and processes them in the same way. Each feature is standardized with a running mean and variance computed from the start of the scan. It is then high-pass filtered at 0.002 Hz with a forward-only second-order Butterworth filter (no low-pass filter; see Results) and standardized again with running statistics. The families are scaled so that each contributes the same total variance, concatenated, and reduced by principal component analysis (PCA) fitted on the training subjects only (20–40 components). The component scores are standardized with running statistics, clipped at ±3 and expanded with lags of 1 to 30 time bins (0.8 to 24 s). The predictors for the volume acquired at trigger time *τ_j_* therefore come from the 30 bins that end at or before *τ_j_*. A ridge regression (Hoerl and Kennard, 1970) maps these predictors to the seven targets. For training, the target series are interpolated to the 0.8-s grid, low-pass filtered at 0.15 Hz and standardized within each scan. Predictions are then read out at the volume times and scored against the common targets described above. The regularization strength *α* ∈ {1, 10, …, 10^7^} is chosen by fourfold cross-validation across training subjects, maximizing the mean per-scan correlation.

#### Ensemble

CABLE averages 12 such members: eight built on aligned features and four without covariance alignment (Table S1). The four members without covariance alignment still standardize every feature with running statistics of the same subject, as described above; we call them unaligned for short. Each member’s predictions are standardized within the scan before averaging. Apart from the first 8-s segment, this rescaling is the only step that is not strictly causal, because it uses each member’s predictions over the whole scan. It uses no fMRI and only sets the relative weights of the members, since Pearson’s *r* is unaffected by a common affine transform. An online implementation would use running statistics instead, a variant we evaluate in Results (‘A strictly causal ensemble’). No component of CABLE uses a GPU or a pretrained model.

### 2.4 Comparison models

#### NeuroBOLT

We ran NeuroBOLT from its released code (commit b51b966) without modification (Li et al., 2024b). We used the cross-subject command of its README with the LaBraM-base checkpoint (batch size 64, 20 epochs). As in its own protocol, one model is trained per target signal, the epoch with the lowest validation mean squared error is selected, and predictions are written for each test scan. We restricted them to the scored volumes. Each model was trained once per signal and split, with one seed. On ds003768 and ds000116 NeuroBOLT received the VU-26 input, because its code expects the 26 Vanderbilt channels, and on ds000116 it was run with TR = 2.0 s. Training the seven models of one split took several GPU-hours. While building our evaluation code, we found and fixed an error in how it captured NeuroBOLT’s test predictions for small test sets. All NeuroBOLT runs used for confirmation were made after the fix, and the records of the invalid runs are kept in the repository.

#### MEL

MEL has no public code, so we reimplemented its first version (arXiv:2608.29304v1, 29 August 2026; Liu et al. 2026a) from its description. We fixed the details that the description leaves open before any confirmatory scoring. EEG (in *μ*V) was band-passed into five bands (*δ* 1–4, *θ* 4–8, *α* 8–13, *β* 13–30 and *γ* 30–45 Hz) with zero-phase fourth-order Butterworth filters, as an offline method would. For each volume, each channel and band contributed log(1 + mean square) over eight non-overlapping 2-s bins ending at the trigger, giving 26 × 5 × 8 = 1,040 inputs, which were standardized with training statistics. *MEL-Ridge* fitted a ridge regression with the penalty for each target chosen from 31 log-spaced values between 10^−1^ and 10^7^ by validation correlation. *MEL-MLP* used a multilayer perceptron (MLP) with one hidden layer of 256 units (GELU activation, dropout 0.2). It was trained with AdamW (learning rate 10^−3^, weight decay 10^−4^, batch size 256) on the mean squared error, with early stopping on validation correlation (patience 20, at most 200 epochs). Predictions of five seeds were averaged. Where we write MEL without a suffix, we mean MEL-MLP, its neural-network readout, unless both readouts are named. MEL’s zero-phase filters let its inputs depend on up to a few seconds of EEG recorded after the trigger, which, if anything, favors MEL.

The first version of the preprint reports leave-one-subject-out correlations of 0.439 (ridge), 0.488 (MLP) and 0.499 (MLP ensemble) on this dataset. These values are above our reimplementation (0.358 for MEL-Ridge and 0.372 for MEL-MLP), and the two MLP values are above CABLE’s 0.438. The preprint does not fully specify its target processing or score aggregation, and its code is not public, so we could not reproduce them. We therefore test differences between models only on identical splits and targets. The revised preprint (version 2, 26 October 2026; Liu et al. 2026b) was posted after our confirmatory analyses and replaces the band-power tokens with Fourier and wavelet estimates. It no longer reports neural-network readouts with subjects held out. For a lagged Fourier ridge with subjects held out it gives 0.377, close to our reimplementation, although the two protocols differ.

### 2.5 Evaluation plan

Earlier exploratory work, not reported here, had evaluated linear models repeatedly on NeuroBOLT’s published test split and on resampled splits that covered all 22 subjects. To avoid reusing those splits, we wrote a new evaluation plan. The plan was written before any model under it was scored and was kept as a file with dated amendments. It was not lodged with a registry, and it entered version control together with the results. We therefore describe the analyses under it as prespecified.

#### Development

All design choices were made with nested leave-one-subject-out cross-validation within 17 subjects: those that NeuroBOLT’s published split assigns to training and validation. These 17 subjects are also part of the confirmation sets on the NeuroBOLT data. The five subjects of NeuroBOLT’s published test split (sub07, sub11, sub16, sub18 and sub21) were not scored during the development of the frozen model. Earlier exploratory work, in which the general feature and readout design was chosen, had scored linear models on them. In each outer fold, one subject was held out and the hyperparameters of every member were selected by inner cross-validation over the other 16. Every configuration tried was logged, including failures. The final method was frozen before any confirmatory score was computed.

#### Confirmation sets

Each frozen method was scored once on each of the following.

- *Fresh splits (C1b, primary)*: 20 newly drawn subject-disjoint splits of the same 22 subjects, generated with a fixed seed, with approximately the proportions of NeuroBOLT’s split (17–18 training, 5–6 validation and 6–7 test scans). Any split identical to one used in earlier work was redrawn.
- *Leave one subject out (C1a)*: cross-validation over all 22 subjects, with validation subjects drawn from the training subjects.
- *Intra-scan (C2)*: NeuroBOLT’s intra-scan protocol, in which each scan is cut into contiguous training, validation and test parts (80/10/10%) separated by 20-s gaps. CABLE was trained either on the scan’s own training part (OWN) or on the training parts of all 29 scans (POOLED); no validation or test segment of any scan was used for training.
- *ds003768 (C3)*: 11 subject-grouped folds of three test subjects (validation subjects drawn from the training subjects), and a secondary zero-shot test in which models trained only on the NeuroBOLT data were applied to all 64 runs.
- *ds000116 (C4)*: six subject-grouped folds and the same zero-shot test.

All models were tested on identical splits and folds, and each selected its own hyperparameters using only the training and validation data of a split. The training sets differed in one respect. CABLE chooses its penalty by cross-validation and is then fitted on the training and validation subjects together. NeuroBOLT, as in its own protocol, and our MEL reimplementations are fitted on the training subjects and use the validation subjects for selection. On the NeuroBOLT data, CABLE was therefore fitted on four to seven more scans per split than the comparison models. A post hoc control refitted CABLE on the training subjects only. The extra scans had been worth 0.014 with each subject held out and 0.007 on the fresh splits, and every lead remained (Section 3.7). We deviated from the plan in two places, both decided before the affected scores were computed. For ds003768, limited GPU concurrency led us to replace leave-one-subject-out with the 11 subject-grouped folds. For the intra-scan protocol, re-running NeuroBOLT would have required 203 further GPU jobs, so we report NeuroBOLT’s published intra-scan figure (Li et al., 2024b), obtained with the same cuts, instead of a re-run.

#### Decision criteria

Before scoring, we required CABLE to exceed both NeuroBOLT and MEL-MLP on the fresh splits (one-sided sign-flip test over splits, *p* < 0.01, with a bootstrap 95% confidence interval (CI) above zero). We also required the same direction under leave-one-subject-out, in the intra-scan protocol and on ds003768. We set a more ambitious target for a “substantial” lead: a mean lead of at least +0.12 over NeuroBOLT and +0.05 over MEL-MLP on the fresh splits. We report all results, whether or not they met these criteria.

#### Reported separately

Two variants were prespecified for separate reporting and are not part of the head-to-head comparison (Table S2). The first adds two members built from electrocardiogram, electrooculogram and electromyogram channels, which NeuroBOLT and MEL do not use. The second adds ds003768 as extra training data and is compared with MEL trained on the same extra data.

### 2.6 Statistics

Comparisons are paired. For leave-one-subject-out and the two external datasets, the unit of inference is the subject (scores averaged over a subject’s scans). The prespecified test for the fresh splits used splits as units. Because the 20 splits share subjects, split-level *p* values are optimistic. We therefore also report a subject-level analysis in which each subject’s score is the mean over all its test appearances. In that analysis, 21 of the 22 subjects appeared in at least one test set; the exception, sub04, had the highest accuracy under leave-one-subject-out. We used sign-flip permutation tests (Nichols and Holmes, 2002), exact for *n* ≤ 20 and otherwise with 200,000 random sign assignments, and percentile bootstrap 95% CIs with 10,000 to 20,000 resamples (Efron and Tibshirani, 1993). For the prespecified directional comparisons we report one-sided *p* values; doubling them gives two-sided values and changes no conclusion. “Wins” are the number of units in which CABLE scored higher. We use “lead” for the difference between CABLE and a comparison model, and “gain” for what a component such as alignment adds. The primary comparisons (fresh splits, against NeuroBOLT and MEL-MLP) were fixed in advance; the other comparisons are secondary, and we did not correct them for multiplicity. Given the small samples typical of simultaneous EEG–fMRI, we emphasize effect sizes and their intervals over *p* values (Poldrack et al., 2020; Varoquaux, 2018).

### 2.7 Development analyses

Within the 17 development subjects we measured the contribution of each component and tested alternatives. The nonlinear readouts were ensembles of MLPs fitted across folds, gradient-boosted trees per signal (Ke et al., 2017) and second-level stacking of member predictions. We also tested frozen embeddings from LaBraM-base (Jiang et al., 2024), computed causally on 4-s and 8-s windows of unaligned or aligned EEG, and two further feature families (aperiodic exponent and offset; amplitude-envelope correlations). We measured data efficiency by training on random subsets of 4, 8, 12 or 16 subjects (three draws per held-out subject for fewer than 16). To estimate how much error comes from hemodynamic timing, we computed two oracle bounds that use the test labels. Predictions were shifted by the best lag between −6 and +1 TR, chosen either per scan or per signal. Finally, we compared, for each scan, accuracy when the subject was held out (leave-one-subject-out) with accuracy when earlier data from the same scan were in training (intra-scan protocol, pooled training). These analyses are exploratory.

### 2.8 Post hoc analyses on the confirmation sets

After the confirmatory scores were computed, we refitted the 12 frozen members on every leave-one-subject-out fold and fresh split with the archived code and saved each member’s predictions. The refitted ensemble reproduced the original predictions (largest absolute difference 2.5 × 10^−6^ over 150 held-out scans). Four analyses followed. First, we scored sub-ensembles (the eight aligned members; the four members without covariance alignment) and one matched pair of members that share features and PCA dimension and differ only in alignment (members 1 and 9, Table S1). Second, we replaced the within-scan standardization of each member’s predictions by standardization with the running mean and variance of its earlier predictions, which removes the only non-causal step after the first 8 s. Third, we measured how accuracy depends on the amount of EEG history. For each held-out scan we scored six consecutive windows from the start of the recording (0.4–2.4, 2.4–4.4, 4.4–6.4, 6.4–10.4, 10.4–14.4 and 14.4–20.1 min) for CABLE, its four unaligned members, NeuroBOLT and both MEL readouts. Time since the start is confounded with changes in the recording itself, so we also restarted CABLE inside each held-out scan. All features, references, running statistics and filters were recomputed from EEG beginning 3.4, 6.7, 10.1 or 13.4 min into the scan, as if the recording had started there. The trained weights were unchanged. The restarted model, and separately its four unaligned members, were compared with their full-history versions on the same volumes, in windows of 0.4–1.4, 1.4–2.4, 2.4–4.4 and 4.4–6.4 min after the restart, averaged over the four restart points. In this analysis, member predictions were standardized over the scored segment, as in the frozen ensemble. A restart at the true start of the scan reproduced the original predictions exactly. Fourth, we compared CABLE with NeuroBOLT and MEL-MLP separately for each of the seven signals, with subjects as units, under leave-one-subject-out. These analyses were not part of the evaluation plan and are exploratory. They were prompted by reviews of a conference abstract of this work.

#### Controls

We then ran five controls. The frozen model was not changed, and all of them are post hoc and exploratory. (a) *Equal training sets.* We refitted the 12 members on the training subjects only, as the comparison models are fitted, with the penalty chosen by the same inner cross-validation. In the opposite direction, we refitted MEL-Ridge on the training and validation subjects, with its penalty chosen by fourfold cross-validation across subjects. (b) *NeuroBOLT by epoch.* From NeuroBOLT’s logs we took its test accuracy at each of the 20 epochs. As an optimistic bound, we also chose the epoch on the test data, separately for each signal and split. (c) *Normalization.* In members 9, 11 and 1, under leave-one-subject-out, we replaced every running per-recording standardization by standardization with the mean and standard deviation of the training scans. We did this with the 0.002-Hz high-pass and without it; without it, no step normalizes within the recording. In the opposite direction, we gave MEL-Ridge running per-recording standardization of its tokens. (d) *Physiology and motion.* We scored the two ridge members built on the cardiac (ECG), ocular (EOG) and muscle (EMG) channels (Table S2) on their own, without scalp EEG. We also regressed their averaged prediction out of each target, for each scan and signal, and scored CABLE against the residual. Sixteen scans of 12 subjects contain the carbon-wire-loop motion sensors. Within these scans we trained a ridge member on the band power of the sensors and, for comparison, members 9 and 1, with each subject held out. (e) *Alignment on ds003768.* We refitted five members on the native channels and the 11 folds of ds003768: member 1 and the four members without covariance alignment. As a check, the refitting code reproduced the frozen ensemble’s predictions on 4 of 4 splits (largest absolute difference 7.9 × 10^−8^). From saved scores we also compared MEL-Ridge with MEL-MLP of one seed and of five seeds. From saved leave-one-subject-out predictions we computed three descriptive quantities for each model. These were the share of variance of its seven predicted series carried by their first principal component, its mean squared correlation with the targets, and its accuracy over the six regional signals alone.

### 2.9 Reverse direction: fMRI to EEG

We applied the same lagged ridge design in the opposite direction. The reverse model is fitted separately, with fMRI as input and EEG power as output; it is not an inversion of the EEG-to-fMRI weights. The predictors were the 64 DiFuMo regional series plus two versions of the global signal (66 series). They were low-pass filtered at 0.15 Hz, standardized within each run, interpolated to the 0.8-s grid and reduced by PCA to 20 components fitted on the training runs. The targets were slow fluctuations of EEG power. We took the log power of each scalp channel (26 on the NeuroBOLT data; the dataset’s own or the shared channels on ds003768) in five bands (1–4, 4–8, 8–13, 13–30 and 30–45 Hz). Each series was band-passed between 0.01 and 0.15 Hz, the range that BOLD sampled every 2.1 s can resolve, and standardized. A further target was global alpha power (alpha log power averaged over channels), an index of vigilance. Because BOLD lags neural activity, each EEG time bin was predicted from fMRI recorded 0–16 s after it (21 leads), so this direction is an offline mapping. Ridge penalties were chosen by fourfold inner cross-validation over subjects. The primary measure for a subject is the median correlation over the channel-by-band targets (130 on the NeuroBOLT data). We first evaluated this design with leave-one-subject-out cross-validation over the 22 subjects of the NeuroBOLT dataset. Chance was estimated by circularly shifting each test run’s predictions against its targets (50 shifts of at least 30 TRs, which preserves the autocorrelation of both series). Control models used only the regional series or only the global signals. Because this design had been developed on the same subjects, these numbers are exploratory.

We then compared it, under a separately prespecified plan, with five nonlinear models trained on identical inputs, targets and splits. Four were an MLP, a temporal convolutional network (TCN), a gated recurrent unit (GRU) network and a Transformer encoder. Each was given fMRI from both before and after every time bin, and therefore at least as much information as the ridge model. The fifth was the bidirectional transcoder of Liu et al. (2022). The transcoder has no public code; we reimplemented it and adapted it from voxels to regional series and from raw EEG to band-power targets. Hyperparameters were chosen on validation scans from grids fixed before scoring, and three seeds were averaged. Paired tests in this benchmark are two-sided. The sets were S1, the 20 fresh splits; S2, the 11 folds of ds003768; and S3, zero-shot transfer from the NeuroBOLT data to ds003768. Another fMRI-to-EEG model has been described in conference proceedings,^1^ but its architecture was not available to us in enough detail to reimplement.

### 2.10 Implementation

Analyses were written in Python with NumPy, SciPy and MNE-Python (Gramfort et al., 2013), and with PyTorch for the neural networks we trained ourselves. They were run in cloud containers; CABLE and MEL-Ridge used CPUs only. A complete development run of one CABLE member (17 folds) took between about half a minute and a few minutes in a single CPU container. Fitting all 12 members for one split therefore took minutes of CPU time, against several GPU-hours for NeuroBOLT.

## 3 Results

### 3.1 CABLE outperforms NeuroBOLT and MEL on unseen subjects

On the 20 fresh subject-disjoint splits of the NeuroBOLT data, CABLE reached a mean correlation of 0.410, compared with 0.300 for NeuroBOLT, 0.333 for MEL-Ridge and 0.348 for MEL-MLP (Fig. 2a and Table 1). It was ahead on all 20 splits against each comparison model. With subjects as the units (Table 2), the lead was +0.110 over NeuroBOLT (95% CI [0.086, 0.133]; 20 of 21 subjects) and +0.066 over MEL-MLP ([0.039, 0.093]; 17 of 21; both one-sided sign-flip *p* < 10^−4^). In the prespecified test with splits as the units, the lead was +0.110 over NeuroBOLT ([0.100, 0.121]; +37%; exact *p* < 10^−6^) and +0.062 over MEL-MLP ([0.051, 0.075]; +18%; *p* < 10^−6^). Both prespecified significance criteria were met. The lead over MEL-MLP also met the prespecified “substantial” target of +0.05. The lead over NeuroBOLT fell short of the +0.12 target, with the upper end of its confidence interval at 0.121.

**Figure 2.**
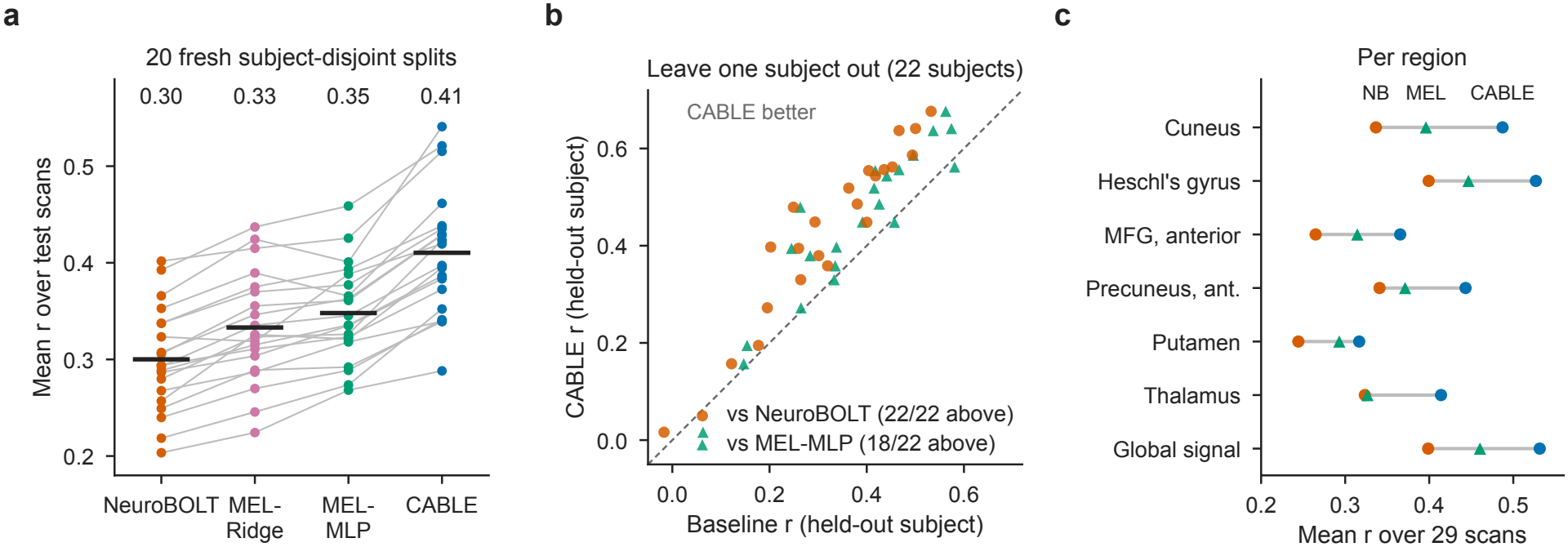
Prediction of BOLD signals in held-out subjects of the NeuroBOLT dataset. **a**, Mean correlation for each of the 20 fresh subject-disjoint splits (the prespecified primary set). Grey lines join the four models on the same split; black bars and numbers are means. No intervals are shown; intervals for the paired differences are in Table 2. **b**, Leave-one-subject-out accuracy for each of the 22 subjects, CABLE against NeuroBOLT (circles) and against MEL-MLP (triangles). Points above the dashed identity line are subjects for which CABLE was more accurate. **c**, Accuracy for each of the seven signals under leave-one-subject-out, averaged over the 29 scans, without intervals. NB denotes NeuroBOLT and MEL denotes MEL-MLP. MEL-Ridge and MEL-MLP are our reimplementations; NeuroBOLT was run from its released code.

**Table 1.** Accuracy of EEG-to-BOLD prediction in held-out subjects. Mean Pearson *r* between predicted and measured BOLD, averaged over the seven signals, then over each subject’s scans and then over subjects. For the 20 fresh splits, scores are averaged over the test scans of each split and then over splits. “Within dataset” models were trained on other subjects of the same dataset; “zero-shot” models were trained only on the NeuroBOLT data. VU-26 denotes the 26-channel input in NeuroBOLT’s layout; native denotes each dataset’s own electrodes (ch., channels); subj., subjects. Dashes mark combinations that were not run. Bold marks the best model in each row. Paired differences with confidence intervals are in Table 2.

| Evaluation | Test set | NeuroBOLT | MEL-Ridge | MEL-MLP | CABLE |
|---|---|---|---|---|---|
| NeuroBOLT data, 20 fresh splits (C1b) | 20 splits | 0.300 | 0.333 | 0.348 | **0.410** |
| NeuroBOLT data, leave one subject out (C1a) | 22 subj. | 0.328 | 0.358 | 0.372 | **0.438** |
| ds003768, within dataset, VU-26 (C3) | 33 subj., 64 runs | 0.285 | 0.312 | 0.331 | **0.378** |
| ds003768, within dataset, native 30 ch. | 33 subj., 64 runs | – | 0.315 | 0.334 | **0.378** |
| ds003768, zero-shot, VU-26 | 33 subj., 64 runs | 0.247 | – | – | **0.305** |
| ds000116, within dataset, VU-26 (C4) | 17 subj., 101 runs | 0.155 | 0.196 | 0.185 | **0.197** |
| ds000116, within dataset, native 34 ch. | 17 subj., 101 runs | – | 0.191 | 0.182 | **0.200** |
| ds000116, zero-shot, VU-26 | 17 subj., 101 runs | 0.159 | – | – | **0.181** |

**Table 2.**
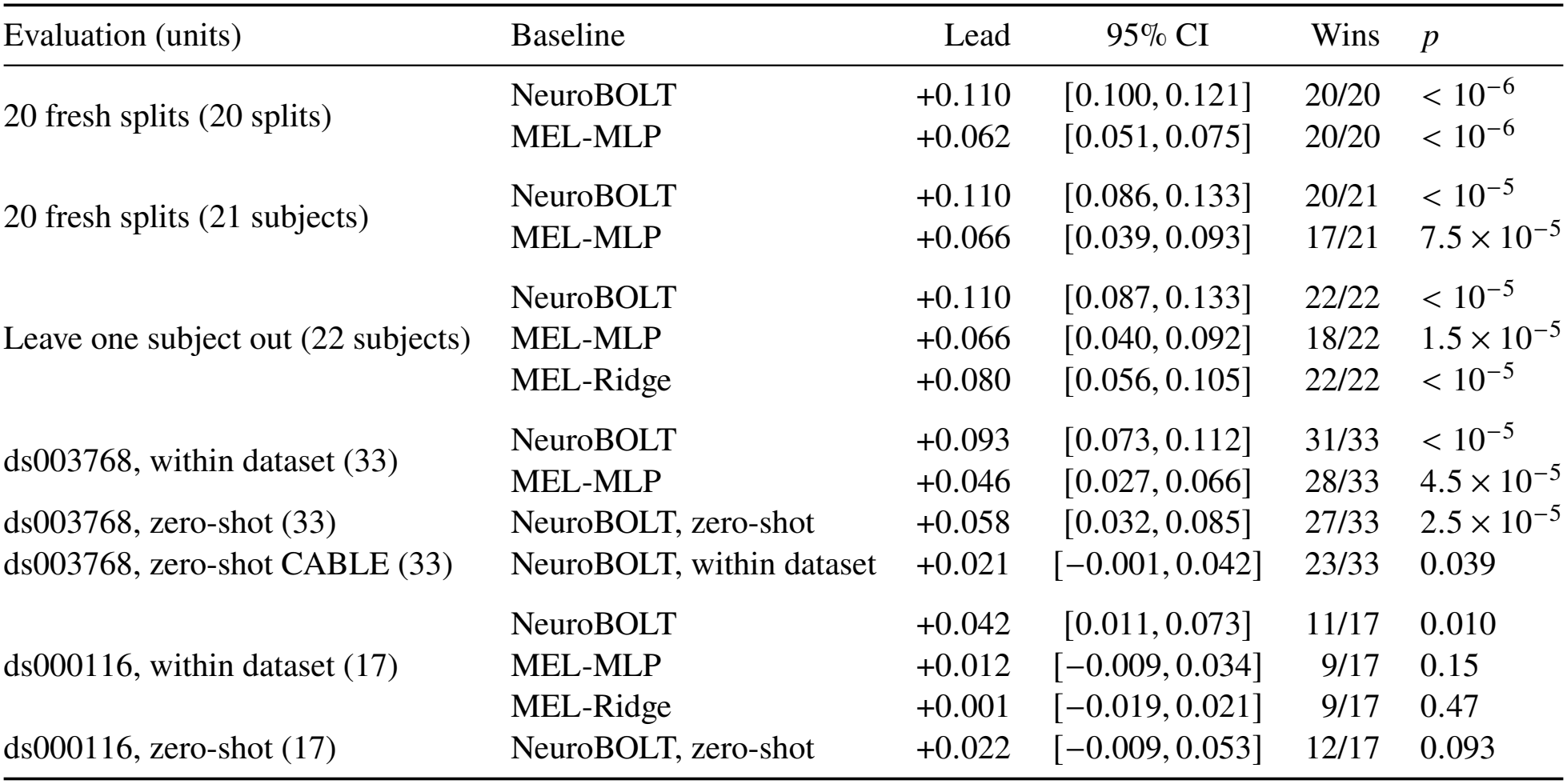
Paired comparisons. Lead is the mean of the per-unit differences (CABLE minus comparison model) with its bootstrap 95% CI; wins is the number of units in which CABLE was more accurate; *p* is from a one-sided sign-flip test (exact for *n* ≤ 20). The prespecified test of the 20 fresh splits used splits as units. Because splits share subjects, we rely on the subject-level analysis below it for inference. External comparisons use the VU-26 input for all models unless stated otherwise.

| Evaluation (units) | Baseline | Lead | 95% CI | Wins | *p* |
|---|---|---|---|---|---|
| 20 fresh splits (20 splits) | NeuroBOLT | +0.110 | [0.100, 0.121] | 20/20 | < 10<sup>−6</sup> |
|  | MEL-MLP | +0.062 | [0.051, 0.075] | 20/20 | < 10<sup>−6</sup> |
| 20 fresh splits (21 subjects) | NeuroBOLT | +0.110 | [0.086, 0.133] | 20/21 | < 10<sup>−5</sup> |
|  | MEL-MLP | +0.066 | [0.039, 0.093] | 17/21 | 7.5 × 10<sup>−5</sup> |
| Leave one subject out (22 subjects) | NeuroBOLT | +0.110 | [0.087, 0.133] | 22/22 | < 10<sup>−5</sup> |
|  | MEL-MLP | +0.066 | [0.040, 0.092] | 18/22 | 1.5 × 10<sup>−5</sup> |
|  | MEL-Ridge | +0.080 | [0.056, 0.105] | 22/22 | < 10<sup>−5</sup> |
| ds003768, within dataset (33) | NeuroBOLT | +0.093 | [0.073, 0.112] | 31/33 | < 10<sup>−5</sup> |
|  | MEL-MLP | +0.046 | [0.027, 0.066] | 28/33 | 4.5 × 10<sup>−5</sup> |
| ds003768, zero-shot (33) | NeuroBOLT, zero-shot | +0.058 | [0.032, 0.085] | 27/33 | 2.5 × 10<sup>−5</sup> |
| ds003768, zero-shot CABLE (33) | NeuroBOLT, within dataset | +0.021 | [−0.001, 0.042] | 23/33 | 0.039 |
| ds000116, within dataset (17) | NeuroBOLT | +0.042 | [0.011, 0.073] | 11/17 | 0.010 |
|  | MEL-MLP | +0.012 | [−0.009, 0.034] | 9/17 | 0.15 |
|  | MEL-Ridge | +0.001 | [−0.019, 0.021] | 9/17 | 0.47 |
| ds000116, zero-shot (17) | NeuroBOLT, zero-shot | +0.022 | [−0.009, 0.053] | 12/17 | 0.093 |

Leaving each subject out in turn gave the same result: 0.438 for CABLE compared with 0.328 for NeuroBOLT, 0.358 for MEL-Ridge and 0.372 for MEL-MLP. CABLE was more accurate than NeuroBOLT for all 22 subjects (+0.110, [0.087, 0.133], +34%, *p* < 10^−5^; Fig. 2b) and more accurate than MEL-MLP for 18 of 22 (+0.066, [0.040, 0.092], +18%, *p* = 1.5 × 10^−5^).

The design of CABLE was chosen on 17 of these 22 subjects, and the lead was the same inside and outside that group. With each subject held out, the lead in the 17 design subjects was +0.110 over NeuroBOLT (17 of 17 subjects) and +0.067 over MEL-MLP (14 of 17). In the five subjects that were not scored during the development of the frozen model, it was +0.111 (5 of 5) and +0.062 (4 of 5). Across the fresh splits, the lead in these five subjects was +0.104 (5 of 5) and +0.074 (5 of 5). The five subjects were easier for every model (CABLE 0.56, NeuroBOLT 0.45 and MEL-MLP 0.50 with each held out). They therefore support the size of the lead but say little about absolute accuracy.

The same five subjects form NeuroBOLT’s published test split. With each of them held out, our re-run of NeuroBOLT scored 0.45 on them, close to the 0.47 it reports for that split. Its lower mean over all 22 subjects (0.33) is therefore consistent with harder remaining subjects and gives no sign of a weaker re-run.

CABLE had the highest mean accuracy for each of the seven signals (Fig. 2c). Accuracy was highest for the global signal (0.53), Heschl’s gyrus (0.53) and the cuneus (0.49), and lowest for the putamen (0.32), where the lead over MEL-MLP was also smallest (+0.024). In the thalamus, CABLE reached 0.41 against 0.32 for NeuroBOLT and 0.33 for MEL-MLP. These values are means over the 29 scans; paired comparisons per signal, with subjects as units, are given with the post hoc analyses below.

Two prespecified variants are reported separately (Table S2). Two extra members built from cardiac, ocular and muscle channels raised CABLE to 0.416 on the fresh splits and 0.445 with each subject held out. What these channels predict on their own is reported in Section 3.7. Adding ds003768 to the training data raised CABLE to 0.413 and 0.443, and MEL-MLP to 0.363 and 0.387.

### 3.2 The lead transfers to a new site, scanner and cap

On ds003768, no EEG–fMRI quantity was computed until CABLE was frozen. There, CABLE reached 0.378 with either input (VU-26 or the dataset’s native 30 electrodes), against 0.285 for NeuroBOLT, 0.312 for MEL-Ridge and 0.331 for MEL-MLP (Fig. 3a and Table 1). On identical input and folds, CABLE was more accurate than NeuroBOLT for 31 of 33 subjects (+0.093, [0.073, 0.112], +33%, *p* < 10^−5^) and than MEL-MLP for 28 of 33 (+0.046, [0.027, 0.066], *p* = 4.5 × 10^−5^; Fig. 3c and Table 2). With native channels, the lead over MEL-MLP was +0.044 ([0.023, 0.065], 25 of 33) and over MEL-Ridge +0.063 ([0.041, 0.085], 27 of 33).

**Figure 3.**
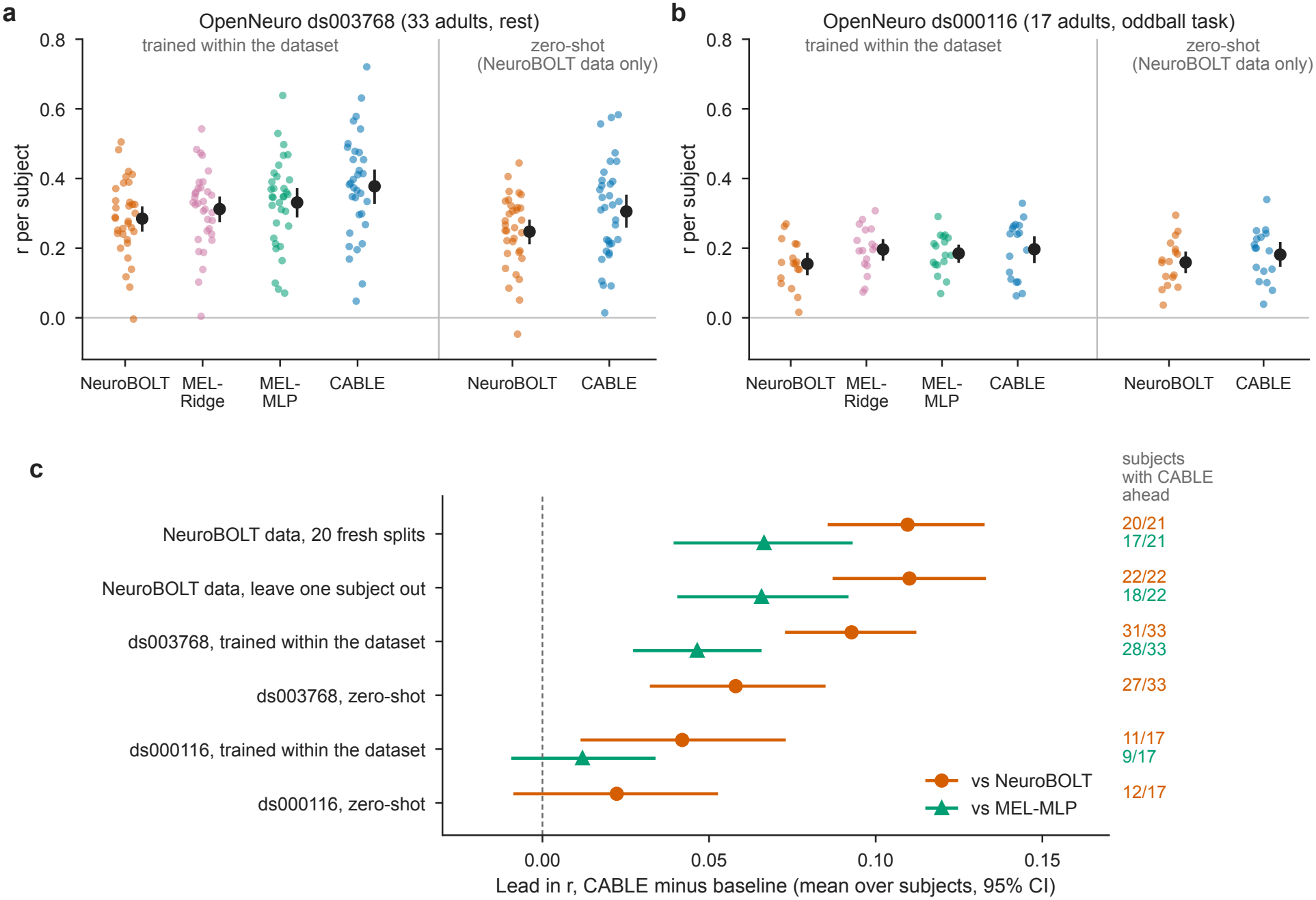
External datasets. **a**, ds003768 (33 adults at rest; different site, scanner and cap). Each point is one subject (mean over that subject’s runs); black points and bars are means over subjects and bootstrap 95% CIs. All models received the same 26-channel input. Left, models trained on other subjects of ds003768 (11 subject-grouped folds); right, models trained only on the NeuroBOLT data (zero-shot; MEL was not evaluated zero-shot). **b**, The same for ds000116 (17 adults, auditory and visual oddball tasks; six folds). **c**, Paired per-subject lead of CABLE over NeuroBOLT (circles) and over MEL-MLP (triangles) in every evaluation, with bootstrap 95% CIs; numbers give the subjects for whom CABLE was more accurate. For the 20 fresh splits, each subject’s score is its mean over all test appearances (21 subjects appeared at least once). MEL-Ridge comparisons are in Table 2.

Trained only on the NeuroBOLT data and applied to ds003768 without any adaptation, CABLE reached 0.305, compared with 0.247 for NeuroBOLT trained on the same data (+0.058, [0.032, 0.085], 27 of 33 subjects, *p* = 2.5 × 10^−5^). Zero-shot CABLE was also at least as accurate as NeuroBOLT trained on ds003768 itself (0.305 vs. 0.285; difference +0.021, [−0.001, 0.042], 23 of 33, one-sided *p* = 0.039). The interval includes zero, so we do not claim that zero-shot CABLE was better. Zero-shot CABLE reached 91% of the accuracy of MEL-MLP trained within the dataset on its native channels (0.305 vs. 0.334).

### 3.3 On a task dataset, the lead over NeuroBOLT holds but the lead over MEL does not

ds000116 differs from the other two datasets in several ways: subjects performed oddball tasks, runs are short (5.7 min), and the EEG electrodes are derived from bipolar pairs. All models were less accurate here (Fig. 3b). CABLE reached 0.197 with the VU-26 input and 0.200 with native channels, against 0.155 for NeuroBOLT, 0.196 for MEL-Ridge and 0.185 for MEL-MLP. The lead over NeuroBOLT replicated (+0.042, [0.011, 0.073], +27%, 11 of 17 subjects, *p* = 0.010; with native channels +0.045, *p* = 0.009). CABLE did not differ from MEL-Ridge (+0.001 with the VU-26 input; +0.009, [−0.013, 0.031], with native channels) or from MEL-MLP (+0.012; native +0.018, [−0.004, 0.040], *p* = 0.07). In the zero-shot test, CABLE scored 0.181 and NeuroBOLT 0.159 (+0.022, [−0.009, 0.053], *p* = 0.09); NeuroBOLT trained on ds000116 itself (0.155) did no better than its zero-shot model. Because the alignment reference is built up over a recording, short runs might have been expected to penalize CABLE. An exploratory check did not support this: the lead over MEL-Ridge was +0.013 in the first half of each run and +0.006 in the second, while every model scored higher in the second half. The task structure, the bipolar-derived channel space and the low overall signal remain untested explanations.

### 3.4 Prediction within a scan

When earlier data from the test scan itself are available for training, the task becomes interpolation within a recording. Under NeuroBOLT’s intra-scan protocol (Table 3), training is matched when each model is fitted on the scan’s own training part (OWN). There, CABLE reached 0.477, below MEL-MLP (0.498) and MEL-Ridge (0.487). It was also below the published intra-scan figures of NeuroBOLT (0.531) and of the first version of MEL (0.543), which were not re-run (Li et al., 2024b; Liu et al., 2026a). The prespecified direction criterion was therefore not met for this protocol with matched training. Pooling the training parts of all 29 scans (POOLED) raised CABLE to 0.551, above MEL-MLP (0.501) and MEL-Ridge (0.420) trained in the same way. The published figures come from models trained on single scans, so the pooled result is not a matched comparison with them. Within a scan, CABLE’s advantage therefore comes from what it learns from other subjects.

**Table 3.** NeuroBOLT’s intra-scan protocol (C2). Each of the 29 scans was cut into contiguous training, validation and test parts (80/10/10%) separated by 20-s gaps; 48 volumes per scan were scored. OWN models were trained on the scan’s own training part only; POOLED models on the training parts of all 29 scans. Values marked “published” are from the NeuroBOLT paper and from the first version of the MEL preprint. They were obtained under this protocol with models trained on single scans and were not re-run. Bold marks the best re-run model in each column.

| Model | OWN | POOLED |
|---|---|---|
| CABLE | 0.477 | **0.551** |
| MEL-MLP (reimplemented, re-run) | **0.498** | 0.501 |
| MEL-Ridge (reimplemented, re-run) | 0.487 | 0.420 |
| NeuroBOLT (published) | 0.531 | – |
| MEL, first version (published) | 0.543 | – |

### 3.5 In development, alignment and ensembling each add about 0.03 and nonlinear capacity adds little

In development (17 subjects, nested leave-one-subject-out; means over their 23 scans), a single ridge member on 2-s spectra without covariance alignment already reached 0.347. This was above both MEL reimplementations evaluated on the same folds (0.311 for MEL-Ridge and 0.324 for MEL-MLP; Fig. 4a and Table S3). Causal Euclidean alignment raised the same member to 0.366, frequency-specific alignment to 0.375 (0.377 with stronger shrinkage), and adding re-centered band covariances to 0.386. An ensemble of four unaligned members reached 0.378 (ten members, 0.383). The frozen 12-member ensemble with aligned members reached 0.404. Alignment added 0.02 to 0.04 to individual members and 0.026 to the ensemble. Averaging four unaligned members added a similar amount (0.031 over the single member). Each of these gains was larger than anything nonlinear readouts added.

**Figure 4.**
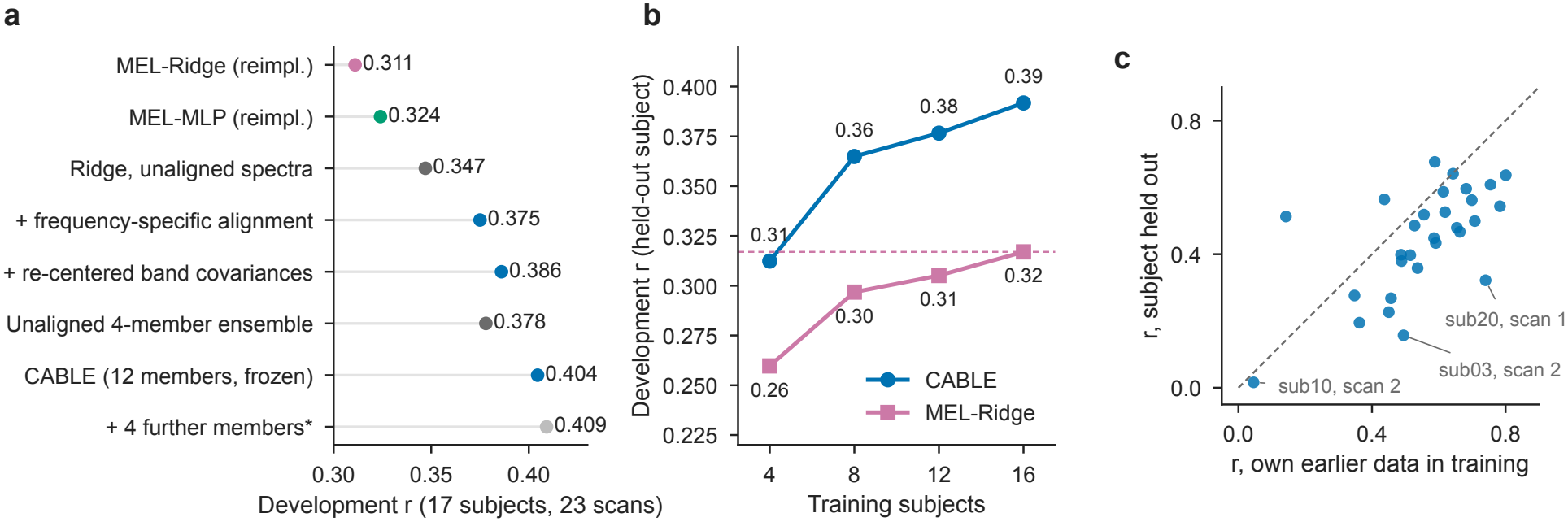
Development ablation, data efficiency and per-scan diagnostics. **a**, Development ablation (17 subjects, nested leave-one-subject-out, means over 23 scans; MEL reimplementations on the same folds). Alignment and re-centering added 0.02–0.04 to single members; the frozen 12-member ensemble reached 0.404. *The last row was explored after CABLE was frozen and is not part of it. **b**, Data efficiency in development: mean accuracy over 17 held-out subjects (three random draws of training subjects each). These subject-level means are slightly lower than the scan-level means in **a**. With four training subjects CABLE was within 0.005 of MEL-Ridge trained on 16 (dashed line). No error bars are shown in **a** and **b**; paired comparisons on held-out subjects are in Fig. 5. **c**, Each point is one of the 29 scans. Horizontal axis, accuracy when earlier data from the same scan were in training (intra-scan protocol, pooled training; 48 scored volumes, so estimates are noisy); vertical axis, accuracy over the whole scan when the subject was held out. Points far below the identity line are scans whose BOLD is predictable from the subject’s own EEG but not through the mapping learned from other subjects.

Nonlinear capacity added little. The main test used MLP ensembles fitted across folds. It was run on an earlier version of the features, which still contained the motion-sensor channels (Supplementary information).

There, the MLP ensembles improved on ridge by at most 0.01 and reached their best validation accuracy after about one epoch. Gradient-boosted trees fitted per signal scored 0.316–0.328 alone and added 0.003 to an ensemble, and an MLP on aligned features added 0.002. Second-level stacking of member predictions (0.405) did not improve on simple averaging (0.404), and stacking with lags or across signals made it worse. Frozen LaBraM embeddings, the representation that NeuroBOLT fine-tunes, scored 0.265–0.305 on their own. Combined with aligned spectra they scored 0.356, below the 0.375 of aligned spectra alone, and added to the frozen ensemble they gained 0.002–0.003. The aperiodic exponent and offset and amplitude-envelope correlations were each weaker than spectra alone. Four extra members together (two built on LaBraM embeddings, one on aperiodic parameters and one on amplitude-envelope correlations) added 0.005 to the ensemble (0.409). Several other ideas did not help: spectra on an axis relative to each subject’s individual alpha frequency (0.345–0.367), exponential forgetting of the reference (0.364–0.371), full re-centered cross-spectral matrices (0.344), and running whitening of the PCA scores. Adding task-based EEG–fMRI from another dataset to training lowered accuracy (0.361, compared with 0.386 for the same member).

Two choices about timing mattered. A causal low-pass filter on the features delays them, and this cost 0.025 (0.357 with the filter and 0.382 without it, for the same four-member ensemble). CABLE therefore applies only a very low high-pass filter. Zero-phase filtering of the raw EEG, which we had used in exploratory work (see Supplementary information), lets features depend on up to about 1.6 s of later EEG. CABLE uses forward-only filters throughout.

### 3.6 Members without covariance alignment already exceed both networks, and alignment adds to the lead

The ablation above comes from development. On the confirmation splits of the NeuroBOLT dataset, the four members without covariance alignment already exceeded both networks, and alignment added 0.027 to the ensemble (Fig. 5a). All numbers in this subsection come from the NeuroBOLT dataset, on which CABLE was designed, and from members fitted on the training and validation subjects. Section 3.7 repeats the decomposition with equal training sets and on ds003768. With each subject held out, the four unaligned members averaged on their own reached 0.411, above MEL-MLP (+0.039, 95% CI [0.014, 0.063], 14 of 22 subjects) and NeuroBOLT (+0.083, [0.060, 0.106], 21 of 22). On the 20 fresh splits they reached 0.382, above MEL-MLP (+0.034, [0.023, 0.046], 18 of 20 splits; interval over splits). A single unaligned member (member 9, 0.386 with each subject held out) did not differ from MEL-MLP (+0.014, [−0.014, 0.041]).

**Figure 5.**
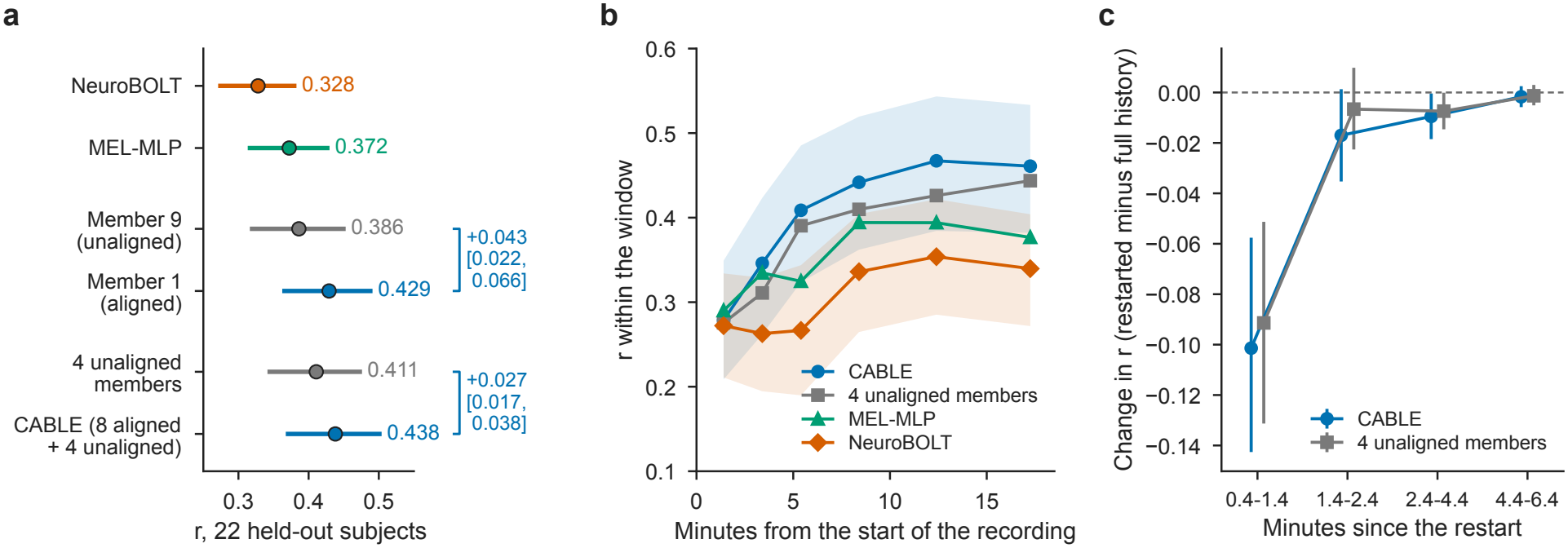
Sources of the lead and the EEG history CABLE needs (post hoc; NeuroBOLT dataset, each of 22 subjects held out). **a**, Mean accuracy with bootstrap 95% CI for the two comparison models, a matched pair of single members without and with covariance alignment (members 9 and 1), the four members without covariance alignment averaged (unaligned), and the full ensemble. Brackets give the paired gain from alignment with its 95% CI. **b**, Accuracy within six consecutive windows from the start of the recording, plotted at window midpoints (mean over 22 subjects) for CABLE, its four unaligned members, MEL-MLP and NeuroBOLT; shading, bootstrap 95% CI for CABLE and NeuroBOLT. MEL-Ridge is given in the text. **c**, Change in accuracy when CABLE (blue) or its four unaligned members (grey) are restarted inside a held-out scan with no EEG history, relative to the same model with full history on the same volumes (mean over four restart points and 22 subjects; bars, bootstrap 95% CI).

Alignment added to this base. The matched aligned member (member 1) scored 0.429, a gain of 0.043 over member 9 ([0.022, 0.066], 18 of 22 subjects). The full ensemble exceeded its four unaligned members by 0.027 ([0.017, 0.038], 18 of 22). The eight aligned members on their own reached 0.430, 0.019 above the four unaligned members ([0.006, 0.034], 15 of 22). On the 20 fresh splits the single-member and ensemble gains were 0.046 ([0.034, 0.059]) and 0.028 ([0.021, 0.035]), each present in all 20 splits; these intervals are over splits, which share subjects. On the ensemble, alignment therefore accounts for about two fifths of the lead over MEL-MLP (0.027 of 0.066) and a quarter of the lead over NeuroBOLT (0.027 of 0.110). The rest was already present in the four unaligned members. This also held with equal training sets, where they led NeuroBOLT by 0.072 ([0.054, 0.091]) and MEL-MLP by 0.028 ([0.007, 0.048]). It held on ds003768 as well, with leads of 0.076 ([0.054, 0.096]) and 0.027 ([0.007, 0.046]; Section 3.7).

Two caveats apply. The 0.027 compares 12 members with 4, so a small part of it may reflect ensemble size; in development, ten unaligned members scored 0.004 above four. The unaligned members also differ from the MEL readouts in several ways: spectral resolution, running per-subject standardization, the lag window, PCA, the subjects used for fitting, and ensembling. Two of these were tested afterwards (Section 3.7). With equal training sets the four members stayed ahead, and single members lost no accuracy without running standardization. We did not separate spectral resolution, the lag window, PCA and ensembling.

#### A strictly causal ensemble

With running instead of within-scan standardization of the members’ predictions, accuracy fell by 0.012 ([0.007, 0.017]) to 0.426 with each subject held out, and by 0.011 to 0.400 on the fresh splits. This strictly causal variant stayed ahead of NeuroBOLT (+0.098, [0.076, 0.121], 22 of 22 subjects) and MEL-MLP (+0.054, [0.029, 0.079], 18 of 22).

#### How much EEG history CABLE needs

CABLE needs about a minute and a half of a subject’s EEG before it is within 0.02 of its full accuracy. At the start of a recording it had no lead over either network for 2.4 min (Fig. 5b,c). In the first scored window (0.4–2.4 min), its accuracy was 0.279, against 0.272 for NeuroBOLT, 0.290 for MEL-MLP and 0.319 for MEL-Ridge, and the interval of every difference included zero. The lead over NeuroBOLT appeared in the second window (from 2.4 min; +0.083, [0.029, 0.145]) and was 0.11–0.14 from then on. The lead over MEL-MLP appeared in the third window (from 4.4 min; +0.084, [0.034, 0.136]) and was 0.05–0.08 afterwards. Every model was less accurate early in the scan, so this pattern mixes CABLE’s warm-up with changes in the recording. The restart analysis separates the two (Fig. 5c). Restarted without history, CABLE scored 0.275 in the first minute, compared with 0.376 for the full-history model on the same volumes (−0.101, [−0.143, −0.058]). The change was −0.017 ([−0.035, 0.001]) from 1.4 to 2.4 min after the restart, −0.010 ([−0.019, −0.0004]) from 2.4 to 4.4 min and −0.002 ([−0.006, 0.003]) from 4.4 to 6.4 min. The four unaligned members showed nearly the same changes (−0.091, −0.007, −0.007 and −0.001). The warm-up therefore comes mainly from the running standardization and filtering that every member shares, and little of it from the covariance references. CABLE needs no fMRI, labels or separate calibration recording from a new subject, but it does need this warm-up.

#### The lead for each signal

With subjects as units and each subject held out, CABLE led NeuroBOLT in all seven signals; the leads ranged from 0.082 to 0.144, and every interval excluded zero. It led MEL-MLP in six of seven, the exception being the putamen (+0.029, [−0.008, 0.066]). In the thalamus, CABLE reached 0.41 against 0.32 for NeuroBOLT and 0.33 for MEL-MLP, a lead of +0.091 ([0.068, 0.114]) and +0.084 ([0.052, 0.116]). Averaged over the six regional signals alone, with the global signal left out, the leads were +0.107 ([0.083, 0.130], 22 of 22 subjects) and +0.065 ([0.040, 0.091], 18 of 22). The seven predicted series largely moved together. Their first principal component carried 79% of the variance of CABLE’s predictions, 77% of NeuroBOLT’s and 83% of MEL-MLP’s, against 64% for the measured signals. The mean squared correlation with the targets was 0.23 for CABLE, 0.14 for NeuroBOLT and 0.17 for MEL-MLP.

### 3.7 Controls for training data, baseline tuning, normalization and physiology

Five controls on the frozen model (Methods) addressed the training sets, NeuroBOLT’s training budget, per-recording standardization, peripheral physiology and the alignment gain outside the design dataset (Table 4).

**Table 4.**
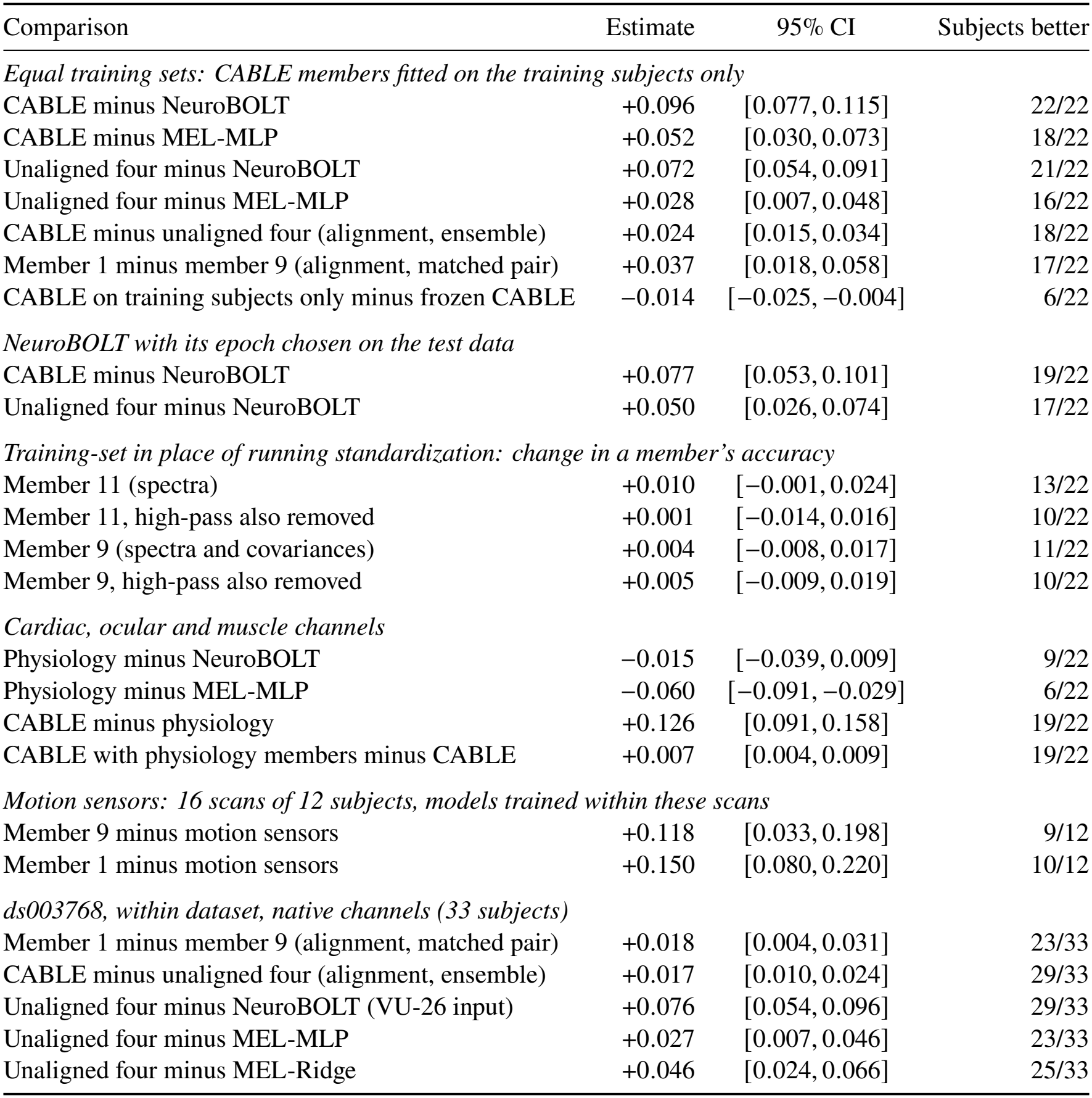
Post hoc controls on the frozen model. Estimate is the mean paired difference in *r*, first-named minus second, with its bootstrap 95% CI. “Subjects better” is the number of subjects in which the first-named scored higher. Rows are for leave-one-subject-out on the NeuroBOLT dataset (22 subjects) unless stated. “Unaligned four” denotes the four members without covariance alignment; members 1 and 9 are the matched pair with and without alignment. “Physiology” denotes two ridge members on the cardiac, ocular and muscle channels, without scalp EEG. Only the first block uses CABLE members fitted on the training subjects only; elsewhere they are fitted as in the frozen model.

| Comparison | Estimate | 95% CI | Subjects better |
|---|---|---|---|
| *Equal training sets: CABLE members fitted on the training subjects only* |  |  |  |
| CABLE minus NeuroBOLT | +0.096 | [0.077, 0.115] | 22/22 |
| CABLE minus MEL-MLP | +0.052 | [0.030, 0.073] | 18/22 |
| Unaligned four minus NeuroBOLT | +0.072 | [0.054, 0.091] | 21/22 |
| Unaligned four minus MEL-MLP | +0.028 | [0.007, 0.048] | 16/22 |
| CABLE minus unaligned four (alignment, ensemble) | +0.024 | [0.015, 0.034] | 18/22 |
| Member 1 minus member 9 (alignment, matched pair) | +0.037 | [0.018, 0.058] | 17/22 |
| CABLE on training subjects only minus frozen CABLE | −0.014 | [−0.025, −0.004] | 6/22 |
| *NeuroBOLT with its epoch chosen on the test data* |  |  |  |
| CABLE minus NeuroBOLT | +0.077 | [0.053, 0.101] | 19/22 |
| Unaligned four minus NeuroBOLT | +0.050 | [0.026, 0.074] | 17/22 |
| *Training-set in place of running standardization: change in a member’s accuracy* |  |  |  |
| Member 11 (spectra) | +0.010 | [−0.001, 0.024] | 13/22 |
| Member 11, high-pass also removed | +0.001 | [−0.014, 0.016] | 10/22 |
| Member 9 (spectra and covariances) | +0.004 | [−0.008, 0.017] | 11/22 |
| Member 9, high-pass also removed | +0.005 | [−0.009, 0.019] | 10/22 |
| *Cardiac, ocular and muscle channels* |  |  |  |
| Physiology minus NeuroBOLT | −0.015 | [−0.039, 0.009] | 9/22 |
| Physiology minus MEL-MLP | −0.060 | [−0.091, −0.029] | 6/22 |
| CABLE minus physiology | +0.126 | [0.091, 0.158] | 19/22 |
| CABLE with physiology members minus CABLE | +0.007 | [0.004, 0.009] | 19/22 |
| *Motion sensors: 16 scans of 12 subjects, models trained within these scans* |  |  |  |
| Member 9 minus motion sensors | +0.118 | [0.033, 0.198] | 9/12 |
| Member 1 minus motion sensors | +0.150 | [0.080, 0.220] | 10/12 |
| *ds003768, within dataset, native channels (33 subjects)* |  |  |  |
| Member 1 minus member 9 (alignment, matched pair) | +0.018 | [0.004, 0.031] | 23/33 |
| CABLE minus unaligned four (alignment, ensemble) | +0.017 | [0.010, 0.024] | 29/33 |
| Unaligned four minus NeuroBOLT (VU-26 input) | +0.076 | [0.054, 0.096] | 29/33 |
| Unaligned four minus MEL-MLP | +0.027 | [0.007, 0.046] | 23/33 |
| Unaligned four minus MEL-Ridge | +0.046 | [0.024, 0.066] | 25/33 |

#### Equal training sets

The frozen CABLE was fitted on the training and validation subjects of each split, and the comparison models on the training subjects only. Fitted on the training subjects only, CABLE reached 0.424 under leave-one-subject-out and 0.403 on the fresh splits. The extra training scans had therefore been worth 0.014 ([0.004, 0.025]) and 0.007 ([0.004, 0.011]; interval over splits). With equal training sets, CABLE led NeuroBOLT by 0.096 ([0.077, 0.115], 22 of 22 subjects) and MEL-MLP by 0.052 ([0.030, 0.073], 18 of 22). On the fresh splits these leads were 0.103 and 0.055 (20 of 20 splits each). With the 21 subjects as units they were 0.103 ([0.079, 0.126]) and 0.060 ([0.033, 0.086]). The four members without covariance alignment reached 0.400 with equal training sets. They remained above NeuroBOLT by 0.072 ([0.054, 0.091], 21 of 22 subjects) and above MEL-MLP by 0.028 ([0.007, 0.048], 16 of 22). On the fresh splits, with the 21 subjects as units, these values were 0.077 ([0.052, 0.102]) and 0.034 ([0.008, 0.060]). Alignment gains changed little: 0.024 ([0.015, 0.034]) for the ensemble and 0.037 ([0.018, 0.058]) for the matched pair, against 0.027 and 0.043 in the frozen fit. In the opposite direction, MEL-Ridge fitted on the training and validation subjects gained 0.009 ([−0.002, 0.019]). It stayed 0.071 below the frozen CABLE ([0.053, 0.090], 21 of 22).

#### NeuroBOLT by epoch

NeuroBOLT’s mean test accuracy peaked at epoch 7 of 20 under leave-one-subject-out (0.331) and at epoch 5 on the fresh splits (0.306). It then declined, to 0.317 and 0.286 at epoch 20, so more epochs would not have helped. With the epoch chosen on the test data, an optimistic bound, NeuroBOLT reached 0.361 and 0.319. The frozen CABLE still led by 0.077 ([0.053, 0.101], 19 of 22 subjects) and 0.092 ([0.084, 0.099], 20 of 20 splits). The four members without covariance alignment also stayed ahead of this bound (+0.050, [0.026, 0.074], 17 of 22 subjects). On ds003768, with the 11 folds as units, the bound gave NeuroBOLT 0.309, against 0.280 with its validation rule. CABLE led it by 0.064 ([0.044, 0.085], 11 of 11 folds).

#### Normalization

Replacing running standardization with training-set standardization did not lower the members without covariance alignment. Member 11 (spectra only) changed by +0.010 ([−0.001, 0.024]) and member 9 (spectra and covariances) by +0.004 ([−0.008, 0.017]). With the high-pass removed as well, the changes were +0.001 ([−0.014, 0.016]) and +0.005 ([−0.009, 0.019]). In that form, with nothing normalized within the recording, member 9 scored 0.391, which is 0.063 above NeuroBOLT ([0.043, 0.084], 20 of 22 subjects). The aligned member 1 changed by +0.005 ([−0.004, 0.013]) with the high-pass and by −0.012 ([−0.027, 0.002]) without it. In the opposite direction, running standardization of its tokens raised MEL-Ridge by 0.006 ([−0.006, 0.018]) under leave-one-subject-out and by 0.008 on the fresh splits ([0.003, 0.012]; interval over splits). Per-recording standardization is therefore not what separates these linear models from the networks. On MEL’s tokens, the five-seed MLP was 0.014 above the ridge readout under leave-one-subject-out ([−0.002, 0.030]) and 0.015 above it on the fresh splits ([0.006, 0.024]; interval over splits). A single-seed MLP was not above ridge (−0.008, [−0.027, 0.012], and −0.004, [−0.015, 0.007]). MEL-MLP’s edge over MEL-Ridge therefore comes from averaging seeds.

#### Physiology and motion

Ridge members on the cardiac, ocular and muscle channels alone reached 0.313 under leave-one-subject-out and 0.284 on the fresh splits. Under leave-one-subject-out this was level with NeuroBOLT (−0.015, [−0.039, 0.009]). It was below MEL-MLP (−0.060, [−0.091, −0.029]) and MEL-Ridge (−0.046, [−0.075, −0.017]). On the fresh splits the difference from NeuroBOLT was −0.016, with an interval over splits of [−0.027, −0.003]. CABLE was 0.126 above these channels ([0.091, 0.158], 19 of 22 subjects), and adding them to CABLE added 0.007 ([0.004, 0.009]). Against the target with the physiology prediction regressed out, CABLE’s accuracy was 0.280 ([0.231, 0.327]), compared with 0.438 against the full target. The partial correlation, with CABLE’s prediction residualized as well, was 0.338 ([0.278, 0.394]). In the other direction, the physiology prediction correlated 0.081 ([0.056, 0.104]) with the target after CABLE’s prediction was regressed out. The motion sensors are present in only 16 scans of 12 subjects, so the estimates for them are imprecise. A ridge member on their band power alone reached 0.277 ([0.212, 0.339]). Trained on the same 16 scans, member 9 was 0.118 above it ([0.033, 0.198], 9 of 12 subjects) and member 1 was 0.150 above it ([0.080, 0.220], 10 of 12). The frozen CABLE scored 0.462 on these scans, and 0.339 ([0.245, 0.425]) against the target with the motion-sensor prediction regressed out. A substantial part of what any of these models predicts at rest is therefore shared with peripheral physiology. Scalp EEG carries most of CABLE’s accuracy beyond it: 0.280 of 0.438 remained after the physiology prediction was removed. NeuroBOLT, a published network, scored within 0.02 of peripheral channels alone. Ocular electrodes also pick up frontal EEG, and scalp EEG contains ocular and muscle signal. The control therefore bounds the overlap and does not separate neural from non-neural sources.

#### Alignment outside the design dataset

On ds003768 (33 subjects, native channels), the aligned member 1 was 0.018 above member 9 ([0.004, 0.031], 23 of 33 subjects), against 0.043 on the NeuroBOLT dataset. The frozen 12-member CABLE was 0.017 above the four members without covariance alignment ([0.010, 0.024], 29 of 33), against 0.027. Alignment therefore added about 0.02 on a dataset that played no part in the design. The four members without covariance alignment reached 0.360 there. They were above NeuroBOLT by 0.076 ([0.054, 0.096], 29 of 33), above MEL-MLP by 0.027 ([0.007, 0.046], 23 of 33) and above MEL-Ridge by 0.046 ([0.024, 0.066], 25 of 33). Member 9 alone did not differ from MEL-MLP (+0.004, [−0.016, 0.024]). As in the confirmation run on ds003768, CABLE’s members were fitted on the training and validation subjects and the comparison models on the training subjects. The equal-training control was not repeated there. On ds000116 the logs give member scores for each of the six folds only. With folds as units and native channels, member 1 was 0.030 above member 9 there ([0.022, 0.040], 6 of 6 folds). For the zero-shot test on ds003768, the logs give one number for each member and no interval. Member 1 scored 0.243 and its unaligned twin, member 9, scored 0.261. The two highest single members were aligned (0.294 and 0.286), and the third was the spectra-only member without covariance alignment (0.284). Alignment is therefore not shown to help transfer across sites.

### 3.8 CABLE needs fewer training subjects than MEL-Ridge

CABLE also needed fewer training subjects than MEL-Ridge. In development, CABLE trained on 4 subjects reached 0.312, within 0.005 of MEL-Ridge trained on 16 subjects (0.317); trained on 8 it reached 0.365, above MEL-Ridge with 16 (Fig. 4b). MEL-Ridge rose from 0.260 with 4 subjects to 0.317 with 16, and CABLE from 0.312 to 0.392. These values are means over the 17 held-out subjects and so differ slightly from the scan-level development scores in Table S3 (0.404 for CABLE and 0.311 for MEL-Ridge). In development, CABLE thus needed about a quarter as many training subjects as MEL-Ridge for the same accuracy. MEL-Ridge held out a quarter of the drawn subjects for validation, whereas CABLE was fitted on all of them. This comparison also does not separate alignment from the rest of the model, because no unaligned ridge model was trained at each size.

### 3.9 The remaining error is specific to the subject or the session

Accuracy varied widely across subjects: with each subject held out, it ranged from *r* = 0.02 (sub10) to 0.68 (sub04). Low accuracy followed two patterns (Fig. 4c). For sub10, BOLD was barely predictable even from earlier data of the same scan (*r* = 0.05), so there was little to recover. For other subjects, BOLD was predictable from their own EEG but not through the mapping learned from other subjects. Across the 29 scans, accuracy averaged 0.551 with the subject’s own earlier data in training and 0.441 for the held-out subject (mean over scans; 0.438 over subjects). The two were correlated across scans (*r* = 0.63), and for 12 scans the gap exceeded 0.15. The clearest cases were sub03 (scan 2: 0.16 for the held-out subject against 0.49 with its own data), sub08 (scan 1: 0.23 against 0.45), sub13 (scan 1: 0.27 against 0.46) and sub20 (scan 1: 0.32 against 0.74).

Differences in hemodynamic timing (Handwerker et al., 2004) explain only part of this. Over the 23 development scans, shifting each scan’s predictions by the best lag chosen with the labels raised accuracy from 0.404 to 0.425 (+0.021). Choosing the best lag separately for each signal raised it to 0.448, an optimistic bound. The best lags ranged from −6 to +1 TR and pointed in both directions, so no fixed correction could capture them, and none could be chosen without labels. The most common nonzero shift, −1 TR (6 of 23 scans; 11 needed no shift), corresponds to also using EEG recorded during the volume’s own acquisition. We did not adopt it, because the comparison models do not receive that input. Calibrating to each scan with a prior-centered ridge (population weights plus a shrunken correction learned from the scan’s own training part) did not improve on the POOLED model in development (0.451–0.467 against 0.462–0.478).

### 3.10 A ridge model of the same design, fitted separately from fMRI to EEG, predicts slow EEG power

The same lagged ridge design, fitted separately with fMRI as input (Methods), predicts the slow (0.01–0.15 Hz) fluctuations of EEG band power from regional fMRI. With each subject held out, the median correlation over the 130 channel-by-band targets, averaged over the 22 subjects, was 0.344 (95% CI [0.293, 0.393]), and global alpha power was predicted with *r* = 0.451 ([0.365, 0.533]; Fig. 6a). Circularly shifted predictions gave −0.002 and −0.003, and the 95th percentile of the shifted values was 0.07 and 0.11. The information was largely regional: a model without the global signals scored the same (0.344 and 0.451), whereas the global signals alone reached 0.291 and 0.385. Finer regional detail also helped. In an earlier run of the same analysis, seven network averages plus the global signal gave 0.306 and 0.416, compared with 0.343 and 0.451 for the 64 DiFuMo regions in that run.

**Figure 6.**
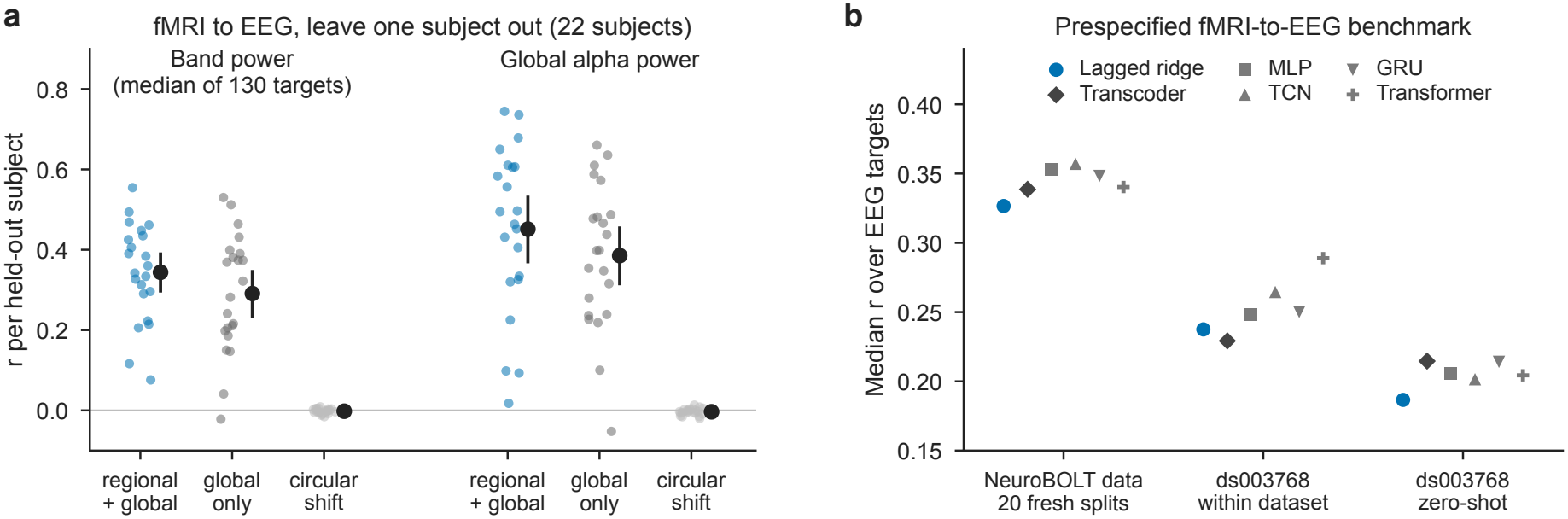
Predicting slow EEG power fluctuations from regional fMRI. **a**, Leave-one-subject-out accuracy of the lagged ridge model for the 22 subjects of the NeuroBOLT dataset. Left, median correlation over 26 channels × 5 bands (0.01–0.15 Hz power envelopes); right, global alpha power, an index of vigilance. Predictors are 64 regional series plus global signals, the global signals alone, or (chance; light grey, near zero) the full model’s predictions circularly shifted against the targets. Black points and bars, means and bootstrap 95% CIs. **b**, Prespecified benchmark on identical splits and targets: the lagged ridge model (blue) against five nonlinear models given the same inputs with context on both sides of each bin. S1, 20 fresh splits of the NeuroBOLT data; S2, ds003768 within dataset; S3, zero-shot from the NeuroBOLT data to ds003768. Values are means over splits (S1) or subjects (S2, S3). No intervals are shown; paired differences are in Table 5 and the text.

**Table 5.**
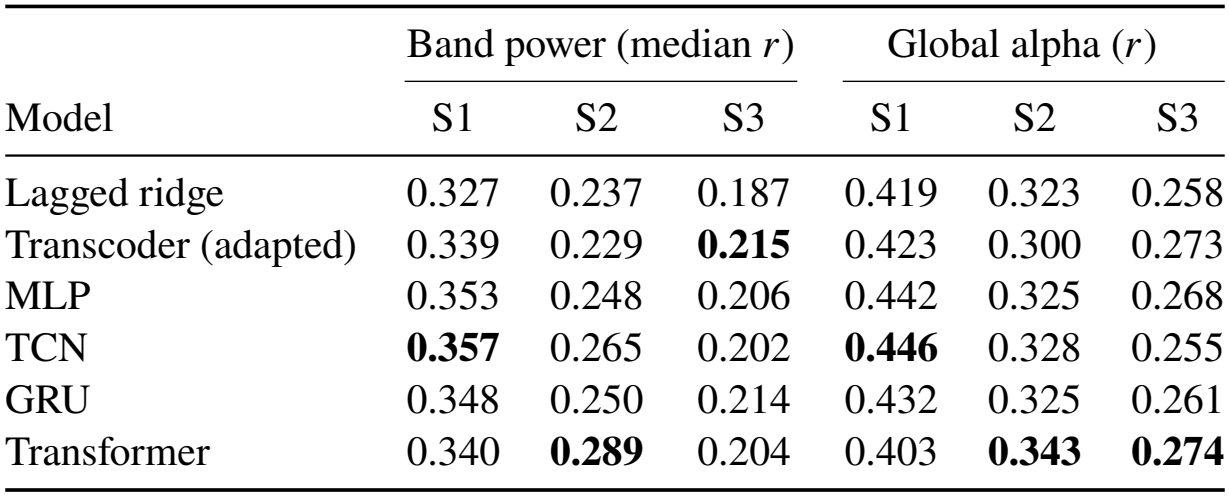
Prespecified fMRI-to-EEG benchmark. Median correlation over channel-by-band EEG targets (primary) and correlation for global alpha power (secondary), averaged over splits (S1) or subjects (S2, S3). Bold marks the best model in each column. For band power, differences between the lagged ridge model and the nonlinear models ranged from −0.031 to −0.012 (S1), −0.051 to +0.008 (S2) and −0.028 to −0.015 (S3). For global alpha, they ranged from −0.027 to +0.017 (S1), −0.021 to +0.022 (S2) and −0.016 to +0.003 (S3). In S1, *p* values treat the 20 splits as units and are therefore optimistic.

|  | Band power (median *r*) |  |  | Global alpha (*r*) |  |  |
| Model | S1 | S2 | S3 | S1 | S2 | S3 |
|---|---|---|---|---|---|---|
| Lagged ridge | 0.327 | 0.237 | 0.187 | 0.419 | 0.323 | 0.258 |
| Transcoder (adapted) | 0.339 | 0.229 | **0.215** | 0.423 | 0.300 | 0.273 |
| MLP | 0.353 | 0.248 | 0.206 | 0.442 | 0.325 | 0.268 |
| TCN | **0.357** | 0.265 | 0.202 | **0.446** | 0.328 | 0.255 |
| GRU | 0.348 | 0.250 | 0.214 | 0.432 | 0.325 | 0.261 |
| Transformer | 0.340 | **0.289** | 0.204 | 0.403 | **0.343** | **0.274** |

In this direction, however, the lagged ridge model was not the most accurate model (Fig. 6b and Table 5). On the 20 fresh splits (S1) it reached 0.327, below the TCN (0.357), the MLP (0.353), the GRU (0.348), the Transformer (0.340) and the adapted transcoder (0.339); every difference was significant (−0.012 to −0.031, two-sided *p* ≤ 0.013). Within ds003768 (S2), the Transformer led (0.289 against 0.237 for ridge) and the TCN was also ahead, while the other differences were not significant. In the zero-shot test (S3), ridge was 0.015–0.028 below every nonlinear model. For global alpha, the differences were smaller. On S1, ridge (0.419) trailed the TCN, MLP and GRU (*p* ≤ 0.001), tied with the transcoder and led the Transformer (+0.017, *p* = 0.014); on S2 and S3 no difference involving ridge was significant. From fMRI to EEG, the lagged ridge model is therefore competitive but not the best model.

### 3.11 Reproduction and later evaluations

After the confirmatory analyses, CABLE was examined further in separate work whose protocols, reports and result files are part of the code repository (see Data and code availability). These evaluations used other data, channel sets and preprocessing and did not include NeuroBOLT or MEL, so we summarize them separately here.

#### Numerical reproduction

An independent re-run that retrained CABLE from the archived source code reproduced the confirmatory scores (0.4381 with each subject held out, 0.4104 on the fresh splits); all 42 splits agreed with the committed values within 10^−4^. This reproduces the computation on data already used; it is not a new confirmation.

#### Further cohorts

CABLE trained on the 22 NeuroBOLT subjects, using 19 electrodes common to all cohorts, was applied without adaptation to four further simultaneous EEG–fMRI cohorts. Mean correlations were averaged over the same seven targets. They were 0.39 in 17 adults from a data release recorded at the National Institute of Mental Health (resting and task scans; doi:10.6084/m9.figshare.28225415.v3) and 0.33 in 32 resting adults from OpenNeuro ds005795. In the two smaller cohorts they were 0.18 in 8 adults scanned at 7 T and 0.01 in 10 adults performing an EEG–fMRI neurofeedback task (OpenNeuro ds002336; Lioi et al. 2020). Acquisition, preprocessing and task differ between these cohorts, so their levels cannot be ranked against one another or against Table 1. They show that accuracy varied widely between cohorts; we did not establish which properties of a recording determine it. Training the same ensemble on 66 subjects (adding OpenNeuro ds006040 and ds002739) raised the mean in all four cohorts (+0.017, +0.037, +0.012 and +0.008). The confidence intervals excluded zero in the two larger cohorts (17 and 32 subjects) and included it in the two smaller ones. Two further ds005795 subjects were excluded because manual quality control had not been completed; their records are kept with the results.

#### What CABLE predicts during movies

On NATVIEW (Telesford et al., 2023) (21 adults watching movies with eyes open), a four-member version of CABLE trained and tested within the dataset predicted cortical BOLD with *r* = 0.15 ([0.12, 0.18]). Heart rate, respiration, pupil size, blinks, gaze and head motion alone predicted it with *r* = 0.30, and adding EEG to these signals raised this only to 0.31. About two thirds of CABLE’s accuracy survived removal of the part predictable from these bodily signals (partial *r* = 0.10).

After the global signal was regressed out of the targets, however, accuracy fell to 0.07. CABLE’s predictions also did not repeat when the same subject watched the same movie again (cross-repeat *r* = 0.01). Consistent with this, using CABLE’s predictions as additional training labels for a stimulus-to-fMRI encoder lowered the encoder’s accuracy, whereas real fMRI of the same content raised it.

## 4 Discussion

A ridge ensemble with causal per-subject alignment predicted BOLD signals in held-out subjects more accurately than two neural-network models: NeuroBOLT, which is built on a pretrained EEG foundation model, and a reimplementation of the first version of MEL. The lead held in a prespecified comparison on identical splits. Against NeuroBOLT, it held for every held-out subject of the main dataset and for all seven signals. It also held on an external dataset recorded at another site, where CABLE trained without any data from that site was at least as accurate as NeuroBOLT trained on it. The lead had two sources. An ensemble of four ridge members without covariance alignment already exceeded both networks on held-out subjects. On the NeuroBOLT dataset, on which CABLE was designed, this also held when the training sets were equal, and it held on ds003768 (Section 3.7). Alignment then added 0.027 to the ensemble and 0.043 to a matched single member with each subject held out on the NeuroBOLT dataset, and 0.028 and 0.046 on the fresh splits. On ds003768 it added 0.017 and 0.018. On CABLE’s features, nonlinear readouts and foundation-model embeddings added at most 0.01 in development. The contribution is a tested linear baseline and a decomposition of its lead. The alignment method itself is taken from earlier work.

### Implications for evaluating EEG-to-fMRI models

Three practices follow from these results, and none is specific to CABLE. First, one subject-disjoint split is not enough. The five subjects of NeuroBOLT’s published test split were easier for every model. NeuroBOLT’s released code scored 0.45 on them, close to the published 0.47, but 0.33 when each of the 22 subjects was held out in turn and 0.30 over 20 fresh splits. Second, new models should be compared with a linear baseline such as this one. Four ridge members without covariance alignment exceeded both networks. The baseline need not be normalized per subject: single members kept their accuracy when training-set standardization replaced running standardization (Section 3.7). In every within-dataset evaluation of Table 1, the mean of our MEL-Ridge reimplementation was also above that of NeuroBOLT. Third, features should pass a test that perturbs future EEG, and channels should be chosen by an explicit list. In our own exploratory work, zero-phase filtering let features depend on about 1.6 s of later EEG. Four motion-sensor channels in the EEG files of 16 scans also raised apparent accuracy (0.366 against 0.324–0.329 without them; Supplementary information).

### Model capacity

With about 20 training subjects, no nonlinear readout we tried on CABLE’s features improved on ridge by more than 0.01 in development. The main MLP test was run on an earlier feature version that contained the motion-sensor channels; there, MLPs reached their best validation accuracy after about one epoch. Stacking, boosted trees and LaBraM embeddings each added 0.005 or less to the ensemble. On MEL’s tokens the picture is mixed. The five-seed MLP readout was 0.014 to 0.019 above the ridge readout on the two resting datasets and 0.011 below it on the task dataset (Table 1). On the NeuroBOLT data a single-seed MLP was not above ridge (−0.008 and −0.004), so the difference there comes from averaging seeds (Section 3.7). NeuroBOLT, the model built on a foundation model, had the lowest mean in every within-dataset evaluation, and a single aligned ridge member (0.429 with each subject held out) had a higher mean than both networks. Other studies have also found that simple baselines match larger EEG models (Jeon et al., 2026; Kim et al., 2026; Lee et al., 2025; Liu et al., 2026b; Yang et al., 2026). Similar findings exist for other neuroimaging prediction problems (He et al., 2020; Schulz et al., 2020). The data-efficiency results agree: with four training subjects, CABLE reached about the accuracy that MEL-Ridge reached with sixteen. These observations do not show that the EEG–BOLD relationship is linear. With 17 to 22 subjects, a nonlinear component that differs between subjects could not be learned even if it exists. Whether nonlinear models would overtake CABLE with much larger simultaneous datasets cannot be decided from these data. Alignment and nonlinear capacity can also be combined: the same causal alignment could be placed in front of a neural network, which we did not test.

### Alignment

A plausible reason for the gain from alignment is the following. Stable properties of a subject and a montage, such as overall amplitude, the spatial mixing of sources at the electrodes and the shape of the spectrum, differ between subjects (Nunez and Srinivasan, 2006; Vorwerk et al., 2014). They carry no information about the scored quantity, because the BOLD targets are standardized within each scan. Whitening each frequency band by a reference that accumulates from the start of the recording removes these stable differences while preserving the slower fluctuations, in vigilance for example, that covary with BOLD (Chang et al., 2016; Liu et al., 2018; Wong et al., 2013). In development, frequency-specific alignment worked better than a single broadband alignment, plausibly because the spatial structure of EEG differs across rhythms. On the NeuroBOLT dataset the gain was 0.027 for the ensemble and 0.043 for the matched pair. On ds003768 it was about 0.02: 0.017 ([0.010, 0.024]) for the ensemble and 0.018 ([0.004, 0.031]) for the matched pair (Section 3.7). In the zero-shot test on ds003768, the aligned member of the pair scored below its unaligned twin (0.243 against 0.261, no interval). Alignment is therefore not shown to help transfer across sites.

The idea is borrowed from transfer learning for brain–computer interfaces (He and Wu, 2020; Zanini et al., 2018) and from covariance-based harmonization for M/EEG regression (Mellot et al., 2023). To our knowledge it has not been used to predict BOLD from EEG; the nearest uses are those of Ju et al. (2024) and Jany et al. (2026). Neither the alignment nor the online update of its reference is new. Online re-centering without labels, and related test-time adaptation, have been used for brain–computer interface classification (Benaroch et al., 2021; Kobler et al., 2022; Kumar et al., 2024; Li et al., 2024a; Wimpff et al., 2023; Xu et al., 2020). What we add is its application to continuous prediction of BOLD, with a separate reference for each frequency band and a strictly past-only estimate, so that no future EEG enters a prediction. The warm-up did not come mainly from the covariance references. Members without covariance alignment showed nearly the same deficit after a restart, so it reflects the running standardization and filters that every member uses. With running instead of whole-scan normalization of the ensemble, which cost 0.012, every step of CABLE after the first 8 s is causal. It could then run online after a warm-up of about a minute and a half. Whether that is useful for a given application is a separate question: in the one neurofeedback cohort we examined, its accuracy was 0.01.

### What CABLE predicts

What CABLE predicts is mostly a subject’s state. Its highest accuracies were for the global signal and for regions whose resting BOLD is strongly linked to arousal and alpha activity (Chang et al., 2016; Goldman et al., 2002), and the global signal at rest is closely related to vigilance (Falahpour et al., 2018; Liu et al., 2018; Wong et al., 2013). Its seven predictions largely moved together, more so than the measured signals. At rest, cardiac, ocular and muscle channels alone reached 0.313, and CABLE’s accuracy against targets with their prediction regressed out was 0.280 (Section 3.7). During movies, bodily signals alone predicted cortical BOLD better than CABLE did, and CABLE’s accuracy fell by about half after removal of the global signal; its predictions did not follow the stimulus. Arousal drives neural and autonomic signals together (Gu et al., 2022), so this does not separate neural from non-neural sources. It does mean that most of what CABLE captures is a subject’s fluctuating state rather than region-specific, stimulus-driven activity. In the reverse direction, regional fMRI predicted EEG power better than global signals alone (0.344 against 0.291), so some regional information is present in at least that direction. For these reasons we regard CABLE as a strong model of state-related EEG–BOLD coupling at rest. It is not a substitute for fMRI, and it failed as a source of training labels for a stimulus encoder.

### Remaining error

The remaining error is concentrated in a subset of subjects. For several of them, BOLD was predictable from their own EEG but not through the mapping learned from others, and neither an oracle temporal shift nor per-scan calibration recovered much of the gap. This points to differences in the EEG–BOLD mapping that are specific to the subject or the session, beyond scaling and mixing at the scalp and beyond hemodynamic timing (Handwerker et al., 2004). Two routes could close this gap: many more training subjects, so that the shared mapping covers more of this variation, or calibration with a short simultaneous recording from the new subject. The later evaluations favor the first: tripling the training pool raised mean accuracy in all four cohorts tested, with intervals excluding zero in the two larger ones. Under NeuroBOLT’s intra-scan protocol, pooling other subjects’ data raised CABLE from 0.477 to 0.551. This suggests that a population prior is a good starting point for such calibration, although with matched single-scan training CABLE was below both MEL readouts.

### The reverse direction

The two directions behaved differently, and the reverse model is a separate fit, so the second direction does not come for free. From EEG to fMRI, CABLE was more accurate than the two networks we compared. From fMRI to EEG, nonlinear models were up to 0.03 better on the NeuroBOLT data and in the zero-shot test, and up to 0.05 better within ds003768. Differences for the vigilance index were small and mostly not significant. The nonlinear models had context on both sides of each bin, and the ridge model only fMRI after it, so part of the gap may reflect context instead of nonlinearity; we did not separate the two. What holds for one direction therefore need not hold for the other.

### Limitations

The samples are small: 22 subjects in the main dataset and 33 and 17 in the external ones, which is typical of public simultaneous EEG–fMRI but limits precision (Varoquaux, 2018). Two of the three datasets were recorded at rest with eyes closed, and on the task dataset CABLE’s lead over MEL did not replicate. In later cohorts, accuracy ranged from 0.39 to 0.01, and we cannot yet say which properties of a cohort determine it. Only six regions and the global signal were predicted, and whole-brain prediction was not tested.

All EEG in this study was recorded inside a scanner and cleaned offline, so use outside a scanner is untested. Cardiac, ocular and muscle channels alone reached 0.313 with each subject held out. Against targets with their prediction regressed out, CABLE’s accuracy was 0.280, compared with 0.438 (Section 3.7). This control was not run on ds003768, and the motion-sensor control covers only 12 subjects. We computed no weight maps of the model and no baseline built on a single vigilance index, so which EEG features carry the prediction is not established.

MEL was reimplemented from the first version of its preprint, and our implementation may differ from the authors’. NeuroBOLT was run with the defaults of its released code. Its test accuracy peaked by epoch 7 of 20, and CABLE led by 0.077 even with NeuroBOLT’s epoch chosen on the test data; other tuning could still change its accuracy. Neither NeuroBOLT nor MEL-MLP was refitted on the training and validation subjects, because both use the validation subjects for epoch selection or early stopping. The equal-training control therefore reduced CABLE’s training set (Section 3.7). Other recent models, among them NVCode, UnEBOLT and UniEFS, were not compared.

CABLE was designed on 17 of the 22 subjects in the main dataset, and those subjects also appear in the confirmation sets. The equal lead in the five other subjects and the results on the two external datasets address this only in part. The gain from alignment was about 0.02 on ds003768, smaller than on the main dataset, and it was not shown in the zero-shot test. On ds003768 only five members were refitted, on native channels, and the training sets there were not equalized. The analyses of alignment, causality, warm-up and single signals on the confirmation sets were post hoc, as were all controls in Section 3.7. The prespecified target of a +0.12 lead over NeuroBOLT on the primary set was missed (+0.110).

The frozen ensemble’s within-scan normalization is not strictly causal; the causal variant was 0.012 less accurate. CABLE also needs a warm-up, in effect a short unlabelled calibration period. Restarted without history it was 0.10 less accurate in its first minute. This was measured on the frozen ensemble and has not been measured for the strictly causal variant. At the start of a recording CABLE had no lead over either network in the first 2.4 min, and its lead over MEL-MLP appeared only from 4.4 min.

Finally, every figure we report is a correlation within scans. It says nothing about whether absolute BOLD levels or differences between subjects can be predicted.

## 5 Conclusion

On held-out subjects at rest, an ensemble of ridge regressions on finely resolved EEG spectra, with each subject’s EEG aligned band by band to that subject’s own past, predicted BOLD signals more accurately than two neural-network models (NeuroBOLT and a reimplementation of the first version of MEL). It did so at a fraction of the computational cost. A new subject supplies no fMRI and no separate calibration recording, only about a minute and a half of EEG as warm-up. On the NeuroBOLT dataset, four ridge members without covariance alignment were already ahead of both networks, and alignment added 0.03 to the ensemble. On ds003768 the same members were also ahead, and alignment added about 0.02. With about 20 training subjects, no nonlinear readout we tried on CABLE’s features improved on ridge by more than 0.01. The error that remains is largely specific to the subject or the session. What the model captures is mostly state-related coupling, and its accuracy varies widely between recordings. Cardiac, ocular and muscle channels alone reached 0.31 at rest, so a substantial part of what these models predict is shared with peripheral physiology. New EEG-to-fMRI models should therefore be compared with linear baselines such as this one on subject-disjoint data. Larger and more varied simultaneous datasets, task recordings and methods that capture individual mappings are the next steps.

## Data and code availability

All data used in this study are public: the NeuroBOLT dataset (released with Li et al. 2024b; https://huggingface.co/datasets/NeurdyLab/NeuroBOLT) and OpenNeuro datasets ds003768 (Gu et al., 2023) and ds000116 (Walz et al., 2013) (https://openneuro.org). Code for every analysis in this paper, the evaluation plan with its amendments, per-split and per-subject results, the scripts that produce the figures and the reports of the later evaluations are available at https://github.com/UnnatPar/CABLE.

## Ethics statement

This study analysed de-identified, publicly available datasets. Ethical approval and informed consent are described in the original publications of these datasets.

## Acknowledgments

We thank the authors of NeuroBOLT and of the ds003768 and ds000116 datasets for making their data and code public.

## Supplementary information

**Table S1.** The 12 frozen CABLE members. Family codes: cf, log spectra without covariance alignment; cc, band covariances without covariance alignment; ea, causal Euclidean alignment; fa, frequency-specific alignment (fa1, 1-Hz bins; shrinkage 10^−3^ unless stated); rc, per-band Riemannian re-centering. The suffix gives the window length in seconds. Members 9–12 use no covariance alignment (“unaligned” in the text). Every member uses the readout described in Methods (running per-subject standardization, 0.002-Hz high-pass, PCA on training subjects, clipping at ±3, lags of 1–30 bins, ridge with inner subject cross-validation).

| Member | Feature families | Aligned | PCA components |
|---|---|---|---|
| 1 | fa_cf2 + rc_cc7_2 | yes | 40 |
| 2 | fa_cf2 + ea_cc7_2 | yes | 40 |
| 3 | ea_cf2 + rc_cc7_2 | yes | 40 |
| 4 | fa_cf4 + rc_cc7_4 | yes | 40 |
| 5 | fa_cf2 (shrinkage 10<sup>−2</sup>) | yes | 20 |
| 6 | ea_cf2 + ea_cc7_2 | yes | 40 |
| 7 | fa1_cf4 | yes | 25 |
| 8 | ea_cf4 + ea_cc7_4 | yes | 40 |
| 9 | cf2 + cc7_2 | no | 40 |
| 10 | cf4 + cc7_4 | no | 40 |
| 11 | cf2 | no | 20 |
| 12 | cc7_2 | no | 30 |

### Two pitfalls found during exploratory work

**Table S2.** Variants prespecified for separate reporting. Mean correlation on the 20 fresh splits (C1b) and under leave-one-subject-out (C1a). The physiology variant adds two members built from electrocardiogram, electrooculogram and electromyogram channels, which NeuroBOLT and MEL do not use. The extra-data variants add all 64 ds003768 runs to every training set.

| Model | C1b | C1a |
|---|---|---|
| CABLE (scalp EEG only, no extra dataset; main result) | 0.410 | 0.438 |
| CABLE + physiology members | 0.416 | 0.445 |
| CABLE + ds003768 as extra training data | 0.413 | 0.443 |
| MEL-MLP + ds003768 as extra training data | 0.363 | 0.387 |
| MEL-Ridge + ds003768 as extra training data | 0.337 | 0.363 |
| NeuroBOLT (reference) | 0.300 | 0.328 |

Before the evaluation plan was written, an earlier version of our covariance features kept every channel not labeled as ocular, muscle or cardiac. In 16 scans this included the four carbon-wire-loop motion sensors, which then entered the average reference and every covariance coordinate; clean 26-channel covariances scored 0.324–0.329 in development against 0.366 for the contaminated version. Separately, zero-phase filtering of the raw EEG let features depend on up to about 1.6 s of later EEG. Both problems were removed before CABLE was designed: all of its features come from an explicit 26-channel allow-list and forward-only filters, and every feature family passes the future-perturbation test. We describe them because both are easy to introduce in simultaneous EEG–fMRI analyses and both inflate apparent accuracy.

**Table S3.** Development log (selected entries). Mean correlation over the 23 scans of the 17 development subjects, in nested leave-one-subject-out cross-validation. Entries below the rule are alternatives and diagnostics; none is part of the frozen model.

| Configuration | Development *r* |
|---|---|
| MEL-Ridge (reimplementation) | 0.311 |
| MEL-MLP, five seeds averaged (reimplementation) | 0.324 |
| Ridge on 2-s spectra without covariance alignment (cf2) | 0.347 |
| + band covariances without alignment | 0.348 |
| Causal Euclidean alignment, spectra | 0.366 |
| Frequency-specific alignment, spectra (shrinkage 10<sup>−3</sup> / 10<sup>−2</sup>) | 0.375 / 0.377 |
| Frequency-specific alignment + re-centered band covariances | 0.386 |
| Ensemble without covariance alignment, 4 / 10 members | 0.378 / 0.383 |
| **CABLE: 12-member ensemble (frozen)** | **0.404** |
| Causal 0.01–0.15 Hz feature filter vs. 0.002 Hz high-pass (same four-member ensemble) | 0.357 vs. 0.382 |
| Gradient-boosted trees per signal (alone) | 0.316–0.328 |
| Stacking of members, same TR | 0.405 |
| with lags | 0.395–0.397 |
| across signals | 0.386–0.396 |
| LaBraM-base embeddings, causal 4-s or 8-s windows (alone) | 0.265–0.305 |
| LaBraM + aligned spectra | 0.356 |
| Aperiodic exponent and offset (alone) | 0.281 |
| Amplitude-envelope correlations (alone) | 0.176–0.182 |
| CABLE + LaBraM members | 0.406–0.407 |
| CABLE + four extra members (LaBraM, aperiodic, envelope correlations) | 0.409 |
| Individual-alpha-frequency-relative alignment | 0.345–0.367 |
| Exponential forgetting of the reference | 0.364–0.371 |
| Full re-centered cross-spectral matrices | 0.344 |
| Aligned spectra + re-centering, with task data from another dataset | 0.361 |
| Prior-centered per-scan calibration (POOLED reference 0.462–0.478) | 0.451–0.467 |

## Footnotes

1 Zhang et al., ICCCS 2025, Communications in Computer and Information Science; doi:10.1007/978-981-95-8978-4_27.

